# Systemic Pathologies Induce a Distinct Quiescent State in Tissue-Resident Stem Cells

**DOI:** 10.64898/2026.12.13.773647

**Authors:** Barbara Gayraud-Morel, Daniela Di Girolamo, Melania Murolo, Patricia Duarte, Indigo Tsz Ching Chan, Vincent Laville, German Belenguer, Antonio Jordán-Pla, Thibaud Metais, Lucia Acampora, Jing Liu, Gary J. He, Angelie C. Shui, Sheung Wai Lam, Pierre-Henri Commere, Robin Wing Hang Wu, Sylvain Paisant, Nadia Naffakh, Rebecca L.Y. Fan, Leo L.M. Poon, Roberto Bruzzone, Isabel Fariñas, Tom H. Cheung, Shahragim Tajbakhsh

## Abstract

Cellular quiescence is fundamental across organisms, but how systemic pathologies alter quiescent stem cells in distal tissues remains poorly understood. Here, influenza virus infection and non-metastatic tumors induce a distinct pathology-associated quiescent state (G_Path_) in skeletal muscle stem cells (MuSCs), fibro-adipogenic progenitors (FAPs), and neural stem cells (NSCs). Unlike canonical quiescence, G_Path_ cells downregulate multiple quiescence regulators yet fail to progress efficiently into the cell cycle; they instead display reduced cell size, diminished metabolic activity, extracellular matrix disruption, and an immune-associated signature. In MuSCs, timed EdU incorporation, Ki67 kinetics, phospho-RB accumulation, and live imaging place the dominant defect before S-phase, revealing a mechanistic uncoupling between activation licensing, early events marking quiescence exit, and proliferative execution where commitment to productive cell-cycle progression follows through early G1 into S phase. This execution block is enforced by coordinated STAT3- and SMAD-dependent inhibitory signaling and accompanied by altered chromatin accessibility. Elevated inflammatory cytokines, including TNFα, partially reproduce the phenotype, while reducing myofibre atrophy through soluble activin receptor type IIB signaling attenuates G_Path_ features. These findings establish G_Path_ as a pathology-induced state in which systemic inflammatory disease selectively restrains proliferative execution across tissue-resident stem cell compartments, identifying a mechanism by which distal pathology regulates regenerative competence.

## INTRODUCTION

Cellular quiescence is adopted by a wide variety of unicellular and multicellular organisms^1–4^. In yeast, quiescence can arise from physiological nutrient limitation, and in vertebrates many tissue-resident stem cells acquire a quiescent state as a default during homeostasis^5,6^. Quiescent cells typically display low metabolic activity and reduced cytoplasmic volume, together with enhanced stress resistance, consistent with the idea that quiescence provides a protective mode that improves survival under adverse conditions through metabolic rewiring and cellular reorganisation. Crucially, quiescence is not merely the absence of proliferation, but an actively maintained physiological state that preserves cell integrity while positioning future responsiveness.

Adult stem cells, including muscle (MuSCs), haematopoietic (HSCs), and neural (NSCs), robustly maintain a reversible quiescent G_0_ state during homeostasis, with shared features including reduced cell size, low metabolic activity, and diminished transcriptional and translational output^2,3,7,8^. These properties are thought to preserve stem-cell integrity while maintaining responsiveness to physiological niche cues and regenerative stimuli. Yet quiescence is not a uniform state. Different stem cell populations, and even quiescent states induced by different contexts within the same population, exhibit distinct molecular signatures^9–11^. In MuSCs, more than a dozen pathways have been identified as “guardians” of quiescence, and unusually, perturbation of individual guardians is often sufficient to trigger cell-cycle entry, illustrating both the active maintenance of quiescence and the absence of a single universally conserved quiescence module^4^. Consequently, the regulatory logic governing entry into, maintenance of, and exit from quiescence remains heterogeneous and incompletely defined^2,3^.

This heterogeneity implies that quiescence is best understood as an integrated physiological state, shaped by both local niche signals and circulating systemic factors. Because standard injury paradigms generate both local inflammatory signals and systemic responses simultaneously, it remains difficult to determine whether altered regeneration during disease reflects direct effects on stem cells, indirect effects through niche remodeling, or changes in systemic cues that gate activation. Systemic disease models, in which pathology is confined to a distal site, offer a stringent setting to disentangle these contributions.

Beyond their effects on myofibres, many pathogens and chronic diseases provoke a host immune response that extends beyond the site of pathology. Influenza virus primarily affects the respiratory tract yet induces systemic cytokine responses. Skeletal muscle pain (myalgia)^12^ can persist for several days and significant muscle wasting can last for months following acute respiratory syndromes^13^. Importantly, influenza viruses typically neither reach the circulation nor replicate in skeletal muscle^14^, making the consequences of viral infection on tissue integrity a largely indirect, cytokine-mediated process. Muscle wasting in an influenza mouse model was associated with the upregulation of the myofibre ubiquitin ligase Atrogin-1, mediated by inflammatory cytokines such as Interleukin-6 (IL-6)^15^. Similarly, tumours can provoke cancer cachexia, characterised by rapid loss of muscle mass, with associated protein catabolism, contributing to lethality independently of the tumour itself^16^. In both contexts, prolonged inflammatory signalling activates muscle catabolic programs^15^, yet how these systemic signals alter tissue-resident stem and niche cell populations, remains largely unexplored.

Critically, systemic disease can alter the baseline state of uninjured tissues through circulating cytokines, metabolites, hormones and altered immune-cell trafficking. Stem cells may therefore interpret regenerative cues within a fundamentally changed systemic environment even in the absence of local damage. Moreover, stem cell activation is often treated as a binary switch, whereas in practice it involves distinct steps: exit from deep quiescence and commitment to productive cell-cycle progression. Distal systemic cues could therefore act at different levels, by altering early activation competence, by restraining commitment to proliferation, or by uncoupling the two.

We introduce a conceptual distinction between two mechanistically separable phases of activation: licensing, denoting early events associated with exit from quiescence and acquisition of proliferative competence, and execution, denoting commitment to productive cell-cycle progression through early G1 and into S phase^17^. This distinction predicts that systemic cues could selectively block execution while licensing proceeds, generating a paradoxical state in which quiescence regulators erode yet productive proliferation does not ensue. Because skeletal muscle regeneration depends on coordinated responses from multiple progenitor compartments, we focused on MuSCs and FAPs, which rapidly proliferate after injury and shape the regenerative niche^18–20^. Systemic cues can modify MuSC quiescence in the absence of direct local injury, as shown by G_Alert_, a primed state induced by distal tissue injury that increases cell size, elevates metabolism and accelerates cell-cycle entry^8,21^, but whether distal disease instead uncouples activation competence from execution remained unknown. Using respiratory influenza infection and tumour-induced cachexia as two models of distal pathology, we find that systemic disease imposes a previously unrecognised quiescent state that restrains timely regenerative activation.

## RESULTS

### Altered muscle stem cell quiescence provoked by distal pathologies

To determine whether systemic physiological stress influences the maintenance of stem cell quiescence in distant, unaffected tissues, we employed two distinct models of distal pathology: a localized respiratory influenza A virus infection and the subcutaneous growth of a non-metastatic Lewis Lung Carcinoma (LLC1) tumor. We specifically focused on the limb skeletal muscle, a site remote from the primary pathological insult, to investigate whether these systemic conditions could provoke alterations in the quiescent state of muscle stem cells (MuSCs). For the influenza model, mice were infected by intranasal droplet inhalation of the mouse-adapted human virus A/PR/8/34 (H1N1) (hereafter PR8)^22^ and hindlimb muscles were collected 7 days post-infection (Figure 1A). Plaque lysis assays performed on hindlimb muscle extracts 7 days post-infection failed to detect virus (data not shown), consistent with previous reports that influenza viruses infect the upper and lower respiratory tracts^23^, but not skeletal muscles^14,24^. Cancer-cachexia was induced by subcutaneous injection of LLC1 cells^25^ into the interscapular area of mice and hindlimb muscles were collected 25 days post injection (Figure 1B). Both models resulted in weight loss (Figures S1 A, B), consistent with muscle wasting and reduction of myofibre cross sectional area (Figures S1 C-E).

**Figure 1.**
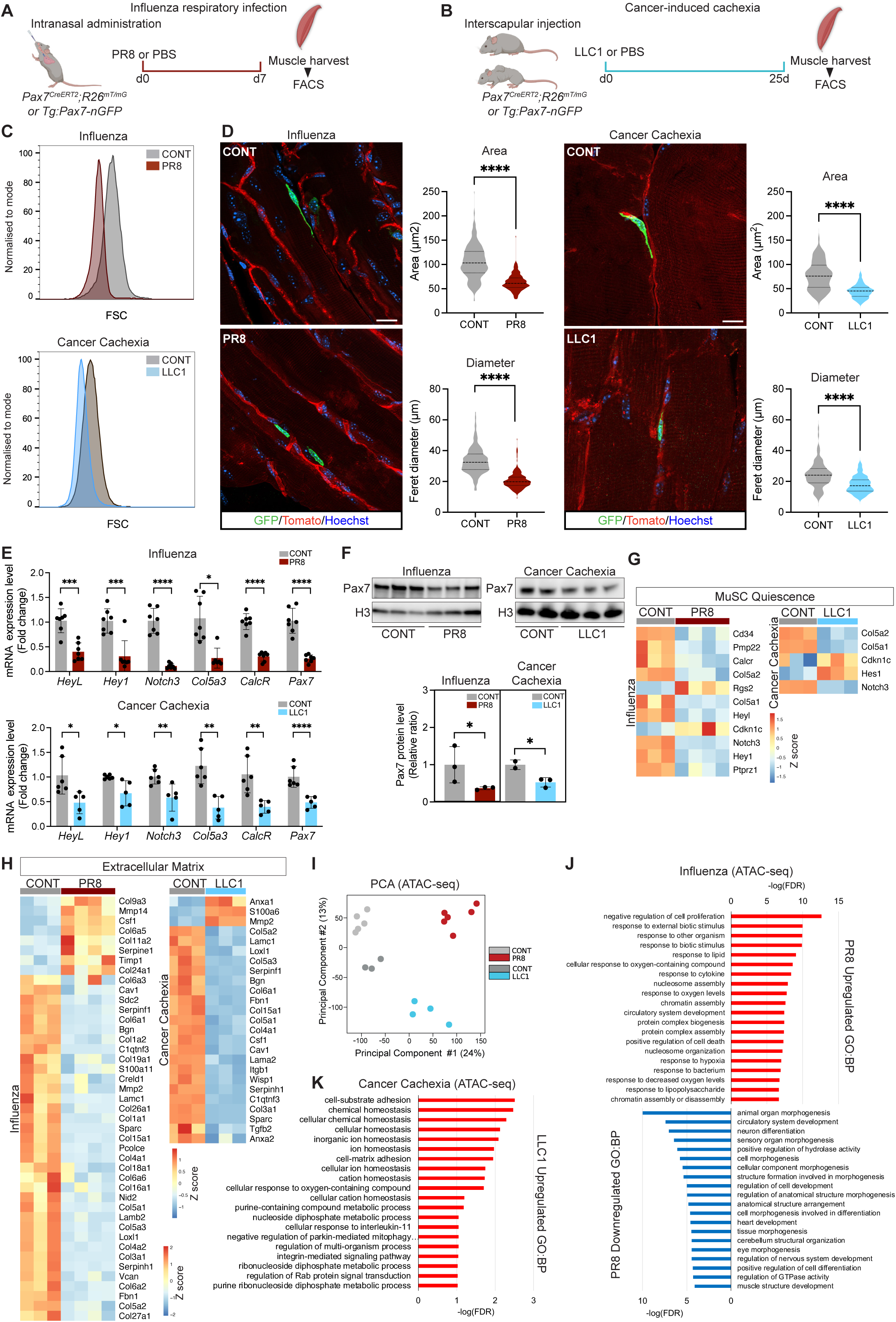
Distal pathologies perturb muscle stem cell quiescence. **A)** Scheme of influenza infection model. The A/Puerto Rico/8/34 (H1N1) (PR8) influenza virus, or PBS for control, was administered via intranasal droplet inhalation. Hindlimb muscles were collected 7 days post-infection for analysis. **B)** Scheme of cancer-cachexia model. LLC1 cells or PBS were injected subcutaneously into the interscapular region. Hindlimb muscles were collected 25 days post-injection for analysis. **C)** Representative FACS histogram of forward scatter (FSC) signal in freshly isolated Pax7-nGFP^+^ MuSCs from hindlimb control and pathological mice. **D)** Representative image and quantification of mGFP^+^ MuSC plasma membrane extension area and Feret diameter in *Pax7^CreERT^*^2^*;R26^mTmG^* mouse TA cryosections. Sections were stained with anti-GFP antibodies to visualise mGFP^+^ MuSC plasma membrane extensions. Left panels show influenza mice (∼600 cells total, n=5 mice/control and PR8). Right panels show cancer-cachexia mice (∼200 to 300 cells total, n=3 mice/control and LLC1). Bar, 20µm. **E)** qRT-PCR analysis of quiescence-related markers in freshly isolated Pax7-nGFP^+^ MuSCs (top panel, influenza, n=7/control and PR8; bottom panel, cancer cachexia, control n=6 and LLC1 n=5, data combined from 2 independent experiments). **F)** Western blot against Pax7 protein on freshly isolated MuSCs. Band intensity was quantified as relative ratio normalised to histone H3 (H3) (Each lane represents MuSCs from the hindlimbs of an individual animal (influenza, n=3/control and PR8; cancer cachexia, n=2 control and n=3 LLC1). **G)** Heatmaps of RNA-seq-derived differentially expressed genes associated with canonical MuSC quiescence^28^. Influenza: bulk RNA-seq from freshly isolated hindlimb Pax7-nGFP^+^ MuSCs from PBS or PR8-infected mice (n=3 control and n=4 PR8). Cancer-cachexia: pseudo-bulk from single-cell RNA-seq of Pax7-nGFP^+^ MuSCs from TA muscles in PBS or LLC1-injected mice. scRNAseq included n=6 control pooled TA and n=6 LLC1 pooled TA. **H)** Heatmaps, generated as in G, of differentially expressed genes associated with extracellular matrix components in both pathological models. **I)** PCA plot of ATAC-seq data from hindlimb MuSCs from *Tg:Pax7-nGFP* PBS and PR8-infected mice (d7), and PBS and LLC1 injected-mice (d25) (influenza, n=5 control and n=6 PR8; cancer cachexia, n=3 control and n=4 LLC1). **J)** GO biological process categories from differentially accessible chromatin regions (DARs) in MuSCs from d7 PR8-infected mice. Both upregulated and downregulated GO categories are shown (top: upregulated, bottom: downregulated). **K)** GO biological process categories from differentially accessible chromatin regions in MuSCs from d25 LLC1-injected mice (upregulated). Error bars represent s.d.; two-sided unpaired t-test, *p <0.05; **p <0.01, ***p<0.001, ****p<0.0001, ns, non-significant.

To evaluate how these pathologies arising outside the limb impact on MuSCs, we isolated MuSCs from hindlimbs and analysed them by flow cytometry. MuSCs from PR8-infected and LLC1-injected mice showed a lower forward scatter (FSC) than control cells, indicating reduced cell size *in vivo* (Figure 1C and Figures S1 F, G). To confirm MuSC cell size variation, we used *Pax7^CreERT^*^2^*:R26^mTmG^* reporter mice, in which the transcription factor Pax7 marks quiescent MuSCs. Mice were treated with tamoxifen prior to virus inhalation or LLC1 injection. Long mGFP+ plasma membrane extensions running along the myofibres are typical features of the quiescent state^26,27^ and were observed in control animals (Figure 1D). In contrast, MuSCs in PR8-infected mice and LLC1-injected mice displayed significantly shortened MuSC membrane extensions as quantified by analysis of confocal images (Figure 1D). Retraction of cytoplasmic extensions is associated with the transition of cells from quiescence to activation and entry into the cell cycle ^26,27^.

Since disruption of distinct classes of molecular regulators of quiescence, including cell-matrix remodelling factors, can promote cell cycle entry^2,3^, we assessed quiescence regulators in freshly isolated MuSCs from influenza and cancer-cachexia mice. Transcripts encoding *Notch3*, Notch targets *HeyL* and *Hey1*, the *Calcitonin receptor* (*CalcR*), and *Collagen type-5 alpha-3* (*Col5a3*) and Pax7 were all downregulated (Figure 1E) suggesting erosion of the quiescent transcriptional program in both pathology models. Consistently, *Pax7* protein was reduced in MuSCs in both models, another indicator of exit from quiescence (Figures 1 E, F), yet no loss of Pax7-nGFP+ MuSCs was observed (Figure S1H). *Myod* mRNA expression (but not protein, data not shown), a hallmark of MuSC activation, was also increased in MuSCs from PR8 infected mice, although not significantly altered in LLC1-injected mice (Figure S1I). These findings suggested a partial shift from a canonical quiescent state in pathological contexts. To validate this shift in cell state, transcriptomic analysis was performed on both pathological models. Principal component analysis revealed distinct clustering of control and pathological MuSCs isolated independently from total hindlimb and isolated gastrocnemius samples, indicating that the pathology-induced state was not restricted to a single muscle preparation (Figure S1J). A similar separation was observed in the cachexia scRNA-seq dataset (Figures S1K–M). In the influenza model, up- and down-regulated differentially expressed genes (DEGs) were nearly equivalent in number (Figure S1L); fewer DEGs were detected in the cachexia model (Figure S1M), a difference that may reflect biological context and differences in analytical depth between bulk RNA-seq and single-cell/pseudobulk analysis. Transcriptomic analysis confirmed significant dysregulation of key molecular regulators of G_0_^28^ phase including *Col5a1, Col5a2, Notch3, Hey1, Heyl* (Figure 1G). Additionally, extracellular matrix proteins emerged as one of the main affected GO categories, showing broad downregulation in both models (Figure 1H), consistent with the observed membrane-retraction phenotype.

ATAC-seq datasets provided further support that the pathology-induced state is not limited to altered transcript abundance. Differential chromatin accessibility in MuSCs identified dynamic changes in regions associated with regulation of proliferation, inflammatory signaling, and repression of differentiation programs in both PR8 infection and cancer cachexia (Figures 1I-K). Together, these data indicate that distal pathology disrupts the regulatory landscape of MuSCs at both transcriptional and chromatin-accessibility levels, defining what we term the G_Path_ state.

### Pathologies hinder cell cycle entry and diminish MuSC metabolism

To determine if the reduction of quiescence gene expression in MuSCs during homeostasis induced early cell cycle entry, we performed proliferation assays *in vivo* (Figure 2A), following muscle injury, and *in vitro,* following Pax7-nGFP+ MuSC isolation (Figure 2B). Unexpectedly, a marked reduction in EdU^+^ cells was observed both *in vivo* and *in vitro* (Figures 2 C, D and Figure S2A), signifying a halt or lag in proliferative activation. Cell size evaluated by flow cytometry showed a marked delay in the expected increase in cell volume accompanying cell activation and proliferation (Figure 2E and Figures S2 B, C). To quantify the extent of this delay, Pax7-nGFP^+^ MuSCs were isolated by FACS from PR8-infected mice, plated, and examined by time-lapse videomicroscopy. Whereas control cells on average performed their first mitosis ∼37 hours after plating, MuSCs from PR8-infected mice underwent cell division on average ∼52 hours (Figure 2F, Movie S1).

**Figure 2.**
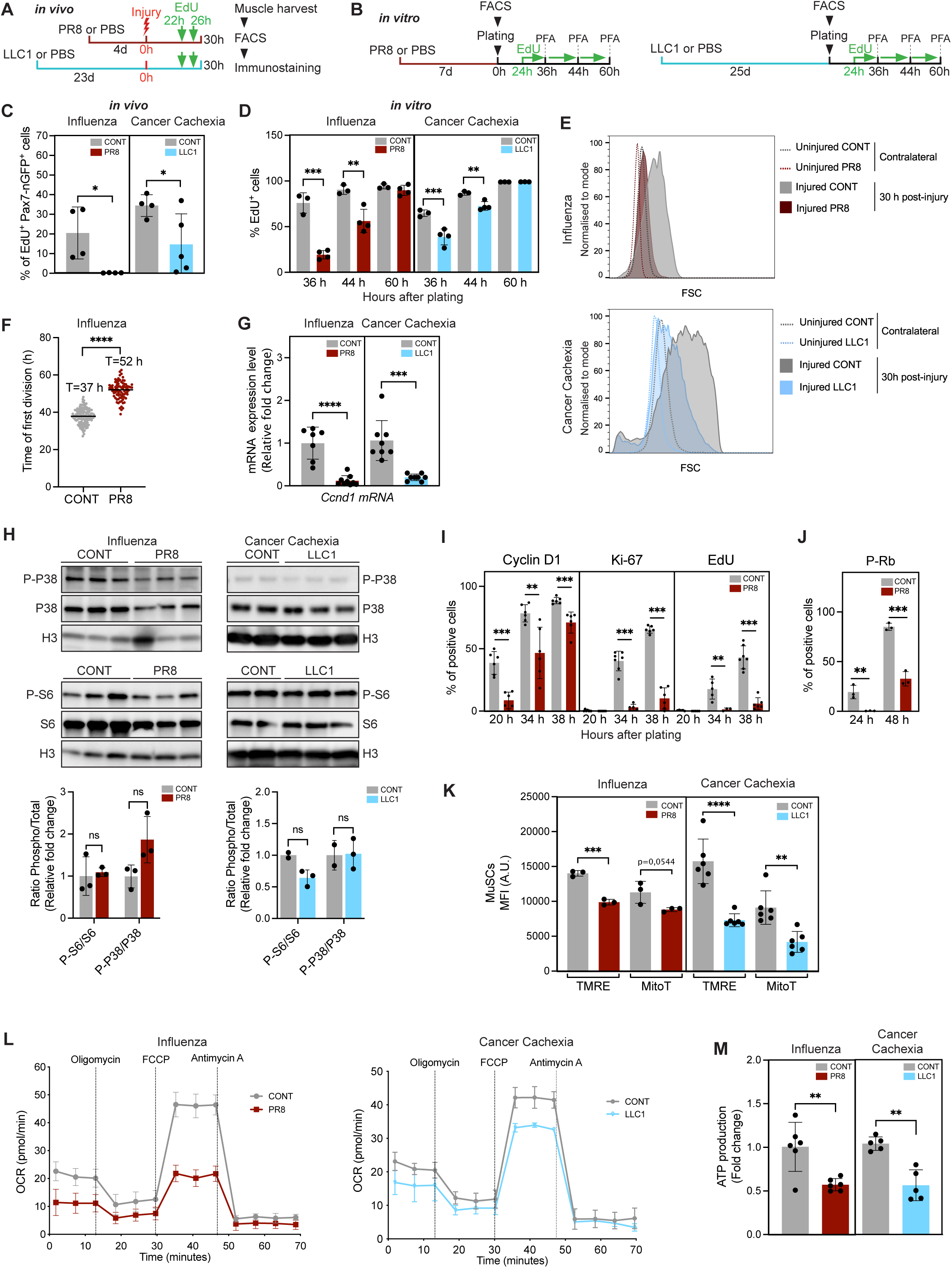
Delayed cell cycle entry and reduced metabolism in MuSCs in pathological mice. **A)** Scheme of *in vivo* EdU proliferation assay. BaCl_2_ was injected in both TA and gastrocnemius muscles 30 h prior to sacrifice. Mice received EdU injections at 8 h and 4 h before muscle harvest. **B)** Scheme of *in vitro* EdU proliferation assay. Pax7-nGFP^+^ hindlimb MuSCs were isolated by FACS and plated for culture. EdU was added either once (EdU at 24 h after plating and fixed at 36 h), twice (24 h and 36 h after plating and fixed at 44 h) or three times (24 h, 36 h and 44 h after plating and fixed at 60 h). **C)** Percentage of EdU^+^ cells in Pax7-nGFP^+^ cells from injured muscles (Influenza, n=4/control and PR8; cancer-cachexia, n=4 control and n=5 LLC1). **D)** Percentage of EdU^+^ myoblasts after 36h, 44h and 60h in culture as described in scheme **B**. (Influenza, n=3 control and n=4 PR8; cancer-cachexia, n=3 control and n=3-4 LLC1). **E)** Representative FACS histogram of FSC signal in Pax7-nGFP^+^ cells from TA and gastrocnemius muscles at 30 h after injury. Histogram of FSC signal for contralateral uninjured muscles is shown as a dashed line. **F)** Time to first division measured by live time-lapse videomicroscopy in MuSCs isolated from control and PR8-infected mice. Live imaging started 22 h after cell plating. Mean time to the first cell division was recorded, showing a mean time of ∼37 h for control and ∼52 h for PR8-infected mice (control, n=3 mice with 86 to 130 divisions scored/mouse; PR8, n=3 mice, with 57 to 87 divisions scored/mouse). **G)** Quantification of *Ccnd1* (CyclinD1) mRNA by qRT-PCR in freshly isolated Pax7-nGFP^+^ MuSCs (Influenza, n=7/control and PR8; cancer-cachexia, n=8/control and LLC1). **H)** Western blot analysis of phospho-p38 (p-p38) and phospho-ribosomal protein S6 (p-S6) in freshly isolated Pax7-nGFP^+^ MuSC (Influenza, n=3/control and PR8; cancer-cachexia, n=2 control; n=3 LLC1). Phosphorylated protein and total protein levels were normalised to H3 protein levels. Graphs show normalised phospho/unphosphorylated protein ratio. **I)** Quantification of percentage of Cyclin D1^+^, Ki-67^+^ and EdU^+^ MuSCs after *in vitro* culture. Freshly isolated MuSCs were plated after FACS and immunostained at 20 h, 34 h and 38 h after plating. EdU was added at 18 h after plating and maintained until fixation (Influenza, n=5-6 control and n=6 PR8; 2 independent experiments). **J)** Quantification of percentage of P-Rb. Freshly isolated MuSCs were plated after FACS and immunostained at 24 h and 48 h (Influenza, n=3 control and n=3 PR8). **K)** Quantification of MitoTracker Deep Red (MitoT) and TMRE fluorescence in freshly isolated Pax7-nGFP^+^ MuSCs (Influenza, n=3/control and PR8; cancer-cachexia, n=6/control and LLC1). **L)** Seahorse extracellular flux analysis of oxygen consumption rate (OCR) of MuSCs in real time under basal condition and in response to mitochondrial inhibitors Oligomycin; FCCP; Antimycin (influenza, n=6/control and PR8; cancer-cachexia, n=5/control and LLC1, combined data from two independent experiments). **M)** Quantification of relative ATP production rate from seahorse analysis. (Influenza, n=6/control and PR8; cancer-cachexia, n=5/control and LLC1, combined data from two independent experiments.). Error bars represent s.d.; two-sided unpaired *t*-test, *p <0.05; **p <0.01, ***p<0.001, ****p<0.0001, ns, non-significant.

Consistent with this, transcriptomic analysis showed reduced expression of cell cycle genes, including *Ccnd1* (CyclinD1) in both models (Figure S2D), and this was confirmed by qRT-PCR (Figure 2G). These observations raised the possibility that checkpoint markers of the G_0_/G_1_ transition might be activated despite delayed EdU uptake during S-phase and delayed mitosis. However, none of the G_0_/G_1_ checkpoint markers examined were activated in freshly isolated MuSCs (Figure 2H and Figure S2 E). To define where the delay in first division arises, we dissected early activation into experimentally tractable transitions using cell cycle markers after plating MuSCs under growth-permissive conditions. Although time-lapse videomicroscopy captures the intervals to first mitosis, it does not resolve whether the additional time accumulates before entry into the cycling program, during early G1 restriction, or after DNA synthesis has initiated. We therefore sampled parallel cultures at defined intervals after plating and quantified Cyclin D1, Ki67, EdU incorporation, and phospho-RB positivity. In control MuSCs, CyclinD1 positivity increased rapidly after plating and preceded the appearance of Ki67 and EdU+ nuclei, consistent with timely exit from deep quiescence into early G1 followed by entry into S phase (Figures 2I, Figure S2F). In MuSCs from PR8-infected mice, the rise in Cyclin D1+ and Ki67+ cells was delayed, and the first appearance and accumulation of EdU^+^ nuclei was shifted accordingly (Figure 2I, Figure S2F). Delayed phospho-RB positivity further indicated that progression through the early G1 commitment step was postponed (Figure 2J). Correlating these kinetics with the distribution of first mitoses observed by live imaging indicated that most of the delay time occurred before S-phase onset, whereas the interval between initial nucleotide incorporation and completion of the first mitosis was comparatively less extended. Therefore, the dominant delay in G_Path_ MuSCs maps to the pre-S phase interval, before or during early G1 commitment.

These findings argue against a model in which reduced proliferation primarily reflects a late cell-cycle block. Instead, pathological MuSCs display delayed acquisition of early cell-cycle markers together with delayed phospho-RB accumulation. This indicates that the major defect lies in timely commitment to productive cycling where quiescence-associated regulators are eroded, yet the execution of proliferation remains restrained. Negative regulators of the cell cycle, including Cdkn1c (p57), were elevated in MuSCs from PR8-infected and LLC1-injected mice (Figure S2D), further supporting delayed early G1 commitment rather than a classical checkpoint arrest after S-phase entry.

Transition from quiescence to activation typically involves metabolic rewiring to meet different energy demands^29–31^. Given the notably smaller cell size and slowed proliferation, we assessed MuSC metabolism. Both MitoTracker Deep Red and TMRE staining, reporting mitochondrial mass and membrane potential activity, respectively, were diminished in freshly isolated MuSCs in both models (Figure 2K). Seahorse analysis confirmed the reduced metabolic status of MuSCs by their lower oxygen consumption rate (OCR) at basal conditions; basal and maximal OxPhos levels and ATP production were reduced in both PR8 and LLC1-bearing mice compared to controls (Figures 2 L, M and Figure S2G). Both pathological models also showed reduced basal and maximal respiration and spare respiratory capacity (SRC) compared to control quiescent cells (Figure S2G), implying that these cells have a lower capacity and ability to respond to stress conditions. Consistent with these findings, genes involved in the mitochondrial respiratory chain were also downregulated (Figure S2H). Therefore, these data reveal an unusual dichotomy in G_Path_ MuSCs where erosion of canonical quiescence regulators is not accompanied by productive cell cycle entry, but instead by metabolic suppression and delayed pre-S-phase commitment.

Together, G_Path_ identifies a pathology-associated quiescent state in which systemic context imposes a constraint on the timing of proliferative commitment, uncoupling erosion of quiescence-associated features from timely execution of cell-cycle progression.

### Altered mesenchymal progenitor quiescence and delayed regeneration in distal pathologies

Given that both pathological models act at a distal site from the limb, we investigated the status of muscle interstitial cells, FAPs (mesenchymal progenitors), which are anatomically separated from myofibres and MuSCs by a basement membrane^3^ and are crucial for muscle regeneration^19,20^. FAPs were isolated by FACS based on their cell surface receptor markers, CD45^-^CD31^-^Sca-1^+^^18^ or from *PDGFRα^H2B-GFP^* mice^32^. Flow cytometry analysis showed that freshly isolated FAPs had a smaller size in both disease models relative to controls (Figures 3A, B). As with MuSCs, both *in vivo* and *in vitro* proliferation assays showed that FAPs in the pathological models were less proliferative than controls (Figures 3C-F). This coincided with reduced *Ccnd1* (*CyclinD1*) expression (Figure S3A) and downregulation of ECM genes including *Sparc*, *Collagen type-1*, *Collagen type-3*, *Fibronectin*, and *Fibrillin* (Figure S3A), mirroring observations in MuSCs. This concordant delay in MuSCs and FAPs is consistent with a shared constraint imposed by systemic pathological context on the transition to productive cell-cycle progression, rather than a selective effect on the myogenic compartment.

**Figure 3.**
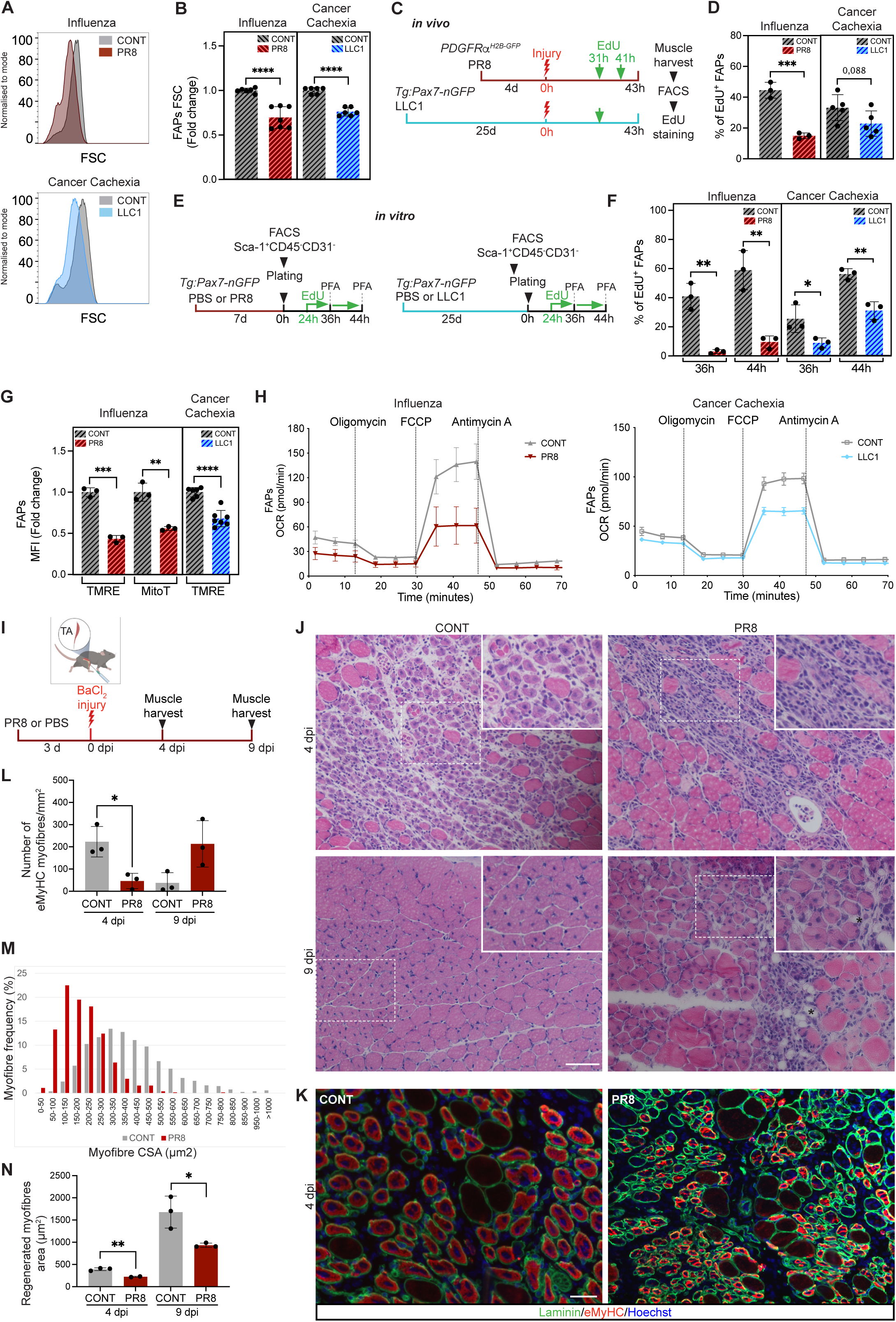
Distal pathologies perturb FAP quiescence and impair regeneration in skeletal muscle. **A)** Representative FACS histograms of FAP cell size (FSC signal) in PR8-infected *PDGFRα^H2BGFP/+^* mice and LLC1-injected *Tg:Pax7-nGFP* mice, compared to controls. **B)** Quantification of FAP cell size by FACS FSC signal (Influenza, n=6 control and n=7 PR8; cancer-cachexia, n=6/control and LLC1, combined data from 2 independent experiments). **C)** Scheme of *in vivo* cell proliferation assay. BaCl_2_ injury was induced 43 h prior to sacrifice in PR8-infected *PDGFRα^H2B-GFP/+^* and LLC1-injected *Tg:Pax7-nGFP* mice. Mice received EdU injections 12 h and 2 h before muscle harvest. **D)** Quantification of EdU^+^ FAPs 43 h after muscle injury (Influenza, n=3/control and PR8; cancer-cachexia, n=5/control and LLC1). **E)** Scheme of *in vitro* cell proliferation. FAPs were isolated by FACS (Sca1^+^ CD45^-^CD31^-^) and cultured for 36 h or 44 h. EdU was added once (24 h after plating and fixed at 36 h) or twice (24 h and 36 h after plating and fixed at 44 h). **F)** Quantification of EdU^+^ labelled FAPs after 36 h or 44 h in culture (n=3/influenza and cancer-cachexia). **G)** Mitochondrial mass (MitoT) and membrane potential (TMRE) measured by FACS in freshly isolated FAPs (Influenza, n=3/control and PR8; cancer-cachexia, n=6/control and n=7/LLC1). **H)** Seahorse extracellular flux analysis (OCR) of FAPs in real time under basal condition and in response to mitochondrial inhibitors Oligomycin; FCCP; Antimycin (Influenza, n=6/control and PR8; cancer-cachexia, n=5/control and LLC1, combined data from two independent experiments). **I)** Experimental scheme of BaCl_2_-induced muscle injury in control and PR8-infected mice. TA muscles were collected at 4 days and 9 days post-injury (dpi). **J)** Representative H&E images of TA-injured muscle sections at 4 dpi and 9 dpi (n=3/control and PR8). Insets show higher magnification of indicated area (dashed line). Bar, 50µm **K)** Representative images of TA muscle sections stained for embryonic myosin heavy chain (eMyHC, red), laminin (green) and Hoechst (blue) in control and PR8-infected mice at 4 dpi. Bar, 40µm. **L)** Quantification of newly formed eMyHC^+^ myofibre density (myofibres/mm^2^) at 4 dpi and 9 dpi (n=3/control and PR8). **M)** Relative frequency distribution of newly formed eMyHC^+^ myofibres cross-sectional areas (n=3/control and PR8). **N)** Mean cross-sectional area of newly formed eMyHC^+^ myofibres at 4 dpi and 9 dpi (n=3/control and PR8). Error bars represent s.d.; two-sided unpaired *t*-test, *p <0.05; **p <0.01, ns, non-significant.

Examination of the metabolic status of FAPs during homeostasis also showed decreased mitochondrial mass (MitoTracker staining) and membrane potential (TMRE staining) in both PR8 and LLC1-bearing mice compared to controls (Figure 3G). Seahorse assays confirmed severely reduced OCR in FAPs in both pathological conditions (Figure 3H). Consistently, basal and maximal respiration rates, as well as ATP production and SRC, were significantly lower in FAPs from PR8 and LLC1-bearing mice (Figure S3B). Accordingly, 43 hours after injury, the metabolic activity and *in vivo* size of FAPs remained diminished compared to controls (Figures S3C, D). We next performed bulk RNA-seq of FAPs isolated from hindlimbs 7 days after PBS or PR8 administration (Figures S3E-H). Principal component analysis showed that FAPs from control and from infected mice were distinct from each other with more than one thousand genes up (n=1671 genes) and down (1374 genes) regulated (Figures S3E and F). Gene ontology analysis highlighted downregulation of ECM and up-regulation of inflammation related genes (Figures S3, G-H), mirroring findings in MuSCs (Figure 1). Consequently, comparison of MuSCs and FAPs transcriptional profiles from PR8-infected mice revealed approximately 300-500 genes commonly differentially regulated (Figure S3I) and enriched for ECM and inflammation categories (Figure S3J). Together, MuSCs and FAPs in both pathological models share a common functional and transcriptional response to distal pathology.

To assess the functional consequences of perturbed quiescence in MuSCs and FAPs, we examined muscle regeneration following injury. Limb (*Tibialis anterior*, TA) muscle was injured by local injection of BaCl_2_, and regeneration was evaluated histologically at 4- and 9-days post-injury (dpi) (Figure 3I). In healthy mice, numerous myofibres with central myonuclei, a hallmark of regeneration, were visible by 4 dpi, whereas PR8-infected mice exhibited sparse nascent myofibres, with persistent infiltration of immune cells and mononucleated muscle cells (Figure 3J). By 9 dpi, control muscles showed robust regenerative areas filled with centrally nucleated myofibres, while PR8-infected mice still displayed areas of immature myofibres and persistent inflammatory cell infiltration (Figure 3J). Embryonic Myosin Heavy Chain (eMyHC), a transient indicator of newly formed myofibres (Figures 3, K-N and Figures S3 K, L), was reduced at 4 dpi in PR8-infected mice, with fewer and smaller eMyHC⁺ fibres compared to controls (Figures 3 K-N). Although eMyHC+ fibre numbers increased by 9 dpi in PR8-infected mice (Figure 3L and Figure S3L), fibres remained smaller in size (Figure 3N), and fat accumulation was apparent (Figure 3J), indicating delayed and qualitatively impaired regeneration. Comparable regenerative impairment was observed in cancer-cachexia mice, as previously reported^33^ (data not shown).

### Inflammatory milieu and muscle atrophy in pathology models

Transcriptomic analysis of MuSCs during homeostasis in these pathology models showed upregulation of immune and stress response genes (Figures S4 A, B). These included transcripts previously annotated to an immunomyoblast (IMB) subpopulation described during regeneration^34^ (Figure S4A), suggesting that systemic inflammation elevates immune gene expression in quiescent MuSCs. To identify factors driving the G_Path_ phenotype, we performed Luminex multi-analyte profiling of serum. Several cytokines, including CCL2, CCL4, CCL7, TNFα, IL-6, and IL-10, were detected, with some being several orders of magnitude upregulated compared to controls (Figures 4 A-C). Given that tumour necrosis factor-α (TNFα) is a pleiotropic cytokine implicated in numerous pathological conditions and tissue regeneration^35^, and known to modulate NSC quiescence^36^, we asked whether exogenous TNFα alone was sufficient to replicate the G_Path_ phenotype (Figure 4D). Repeated TNFα injections reduced metabolic activity in MuSCs (by MitoTracker and TMRE; Figure 4E), and diminished proliferation (EdU incorporation; Figure 4F). However, TNFα blockade by anti-TNFα antibody in PR8-infected mice (Figure S4C), which significantly reduced circulating TNFα (Figure S4D), did not rescue the metabolic and proliferation defects (Figures S4 E, F), indicating that additional circulating factors contribute to the G_Path_ state. These could act directly on MuSCs and FAPs, indirectly via niche remodeling, or through myofibre atrophy (Figures S1 C-E).

**Figure 4.**
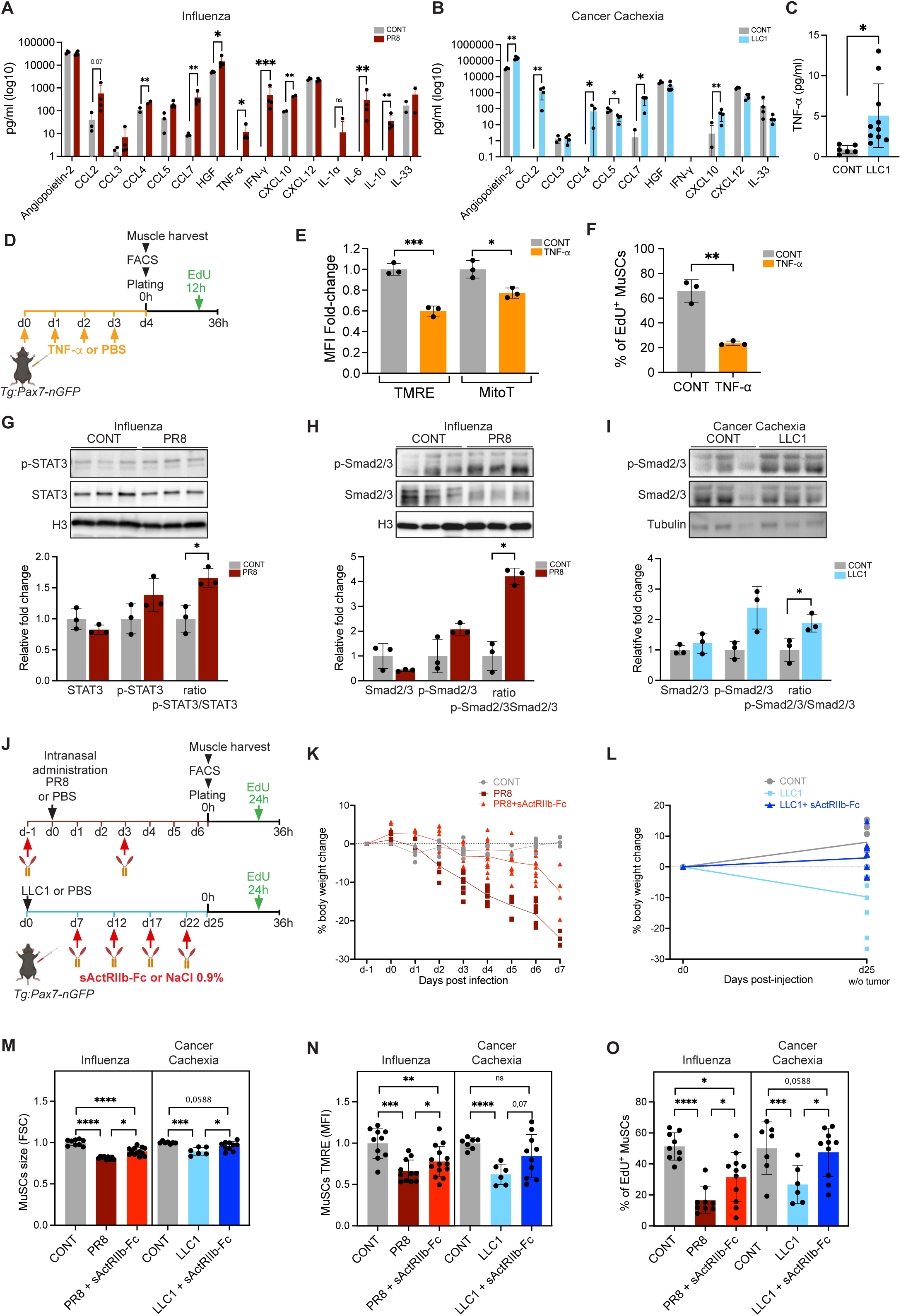
TNFα injection partially reproduces G_Path_ phenotypes and sActRIIb-Fc treatment provides partial rescue. **A)** Luminex multiplex analysis of serum cytokines and inflammatory mediators from PR8-infected mice at day 7 (n=2-3 control, n=2-4 PR8, measured in duplicate). **B)** Luminex multiplex analysis of serum cytokines and inflammatory mediators in LLC1-injected mice at day 25 post-injection (n=3 control, n=4 LLC1, measured in duplicate). **C)** Elisa quantification of TNFα concentration in serum from 25 days LLC1-injected mice (n=6 control and n=10 LLC1, combined data from 2 independent experiments). **D)** Scheme of TNFα injection protocol *in vivo*. Mice received daily intraperitoneal injections of 5µg recombinant TNFα for 4 days. **E)** Quantification of MitoT and TMRE fluorescence in MuSCs from TNFα-injected mice (n=3/group). **F)** Quantification of EdU^+^ in MuSCs isolated from control and TNFα-injected mice and cultured for 36 h. EdU was pulsed 12 h before fixation (n=3 control and TNFα). **G)** Western blot analysis of phospho-STAT3 and total STAT3 in freshly isolated Pax7-nGFP+ MuSCs from influenza mice (n=3 control and PR8). Western blot represents one of 3 individual experiments. Phosphorylated and total protein levels were normalised to H3. **H)** Western blot analysis of phospho-SMAD2/3 and total SMAD2/3 in freshly isolated Pax7-nGFP+ MuSCs from influenza mice (n=3 control and PR8). Phosphorylated and total protein levels were normalised to H3. **I)** Western blot analysis of phospho-SMAD2/3 and total SMAD-2/3 in freshly isolated Pax7-nGFP+ MuSCs from cachexia mice (n=3, control and LLC1). Phosphorylated and total protein levels were normalised to Tubulin. **J)** Scheme of sActRIIb-Fc administration protocol in PR8-infected or LLC1-injected mice. Influenza: mice received 2 injections of 5mg/kg of sActRIIb-Fc (PR8+sActRIIFc mice) or NaCl 0.9% (PR8 mice) at 1 day before and 3 days after infection. Controls received PBS at d0. Cancer-cachexia: mice received injections of 5mg/kg sActRIIb-Fc (LLC1+sActRIIFc mice) or NaCl 0.9% (LLC1 mice) at days 7, 12, 17 and 22 after LLC1 injection. Controls received PBS at d0. **K)** Percentage body weight change in PR8-infected mice treated with or without sActRIIb-Fc treatment. **L)** Percentage body weight change in LLC1-injected mice treated with or without sActRIIb-Fc treatment. **M)** Quantification of MuSC cell size by FACS FSC signal following sActRIIb-Fc treatment, expressed as fold change relative to control (Influenza, n=9/control and PR8; and n=13 PR8+sActRIIb-Fc; cancer-cachexia, n=7 control, n=6 LLC1, and n=10 LLC1+sActRIIb-Fc). **N)** Quantification of TMRE fluorescence in MuSCs following sActRIIb-Fc treatment (influenza, n=9/control and PR8, n=13 PR8+sActRIIb-Fc; cancer-cachexia, n=7 control; n=6 LLC1, and n=10 LLC1+sActRIIb-Fc). **O)** Quantification of EdU incorporation in MuSCs cultured for 36 h following sActRIIb-Fc treatment. Freshly isolated MuSCs were pulsed with EdU 12h before fixation (Influenza, n=9/ control and PR8, n=13 PR8+sActRIIb-Fc; cancer-cachexia, n=7 control; n=6 LLC1, n=10 LLC1+sActRIIb-Fc). Data in M–O are combined from three independent experiments. Error bars represent s.d.; two-sided unpaired *t*-test, *p <0.05; **p <0.01, ***p<0.001, ns, non-significant. For A and B, Wilcoxon rank-sum test, and adjusted p-values *p <0.05; **p <0.01, ***p<0.001

To identify pathway-level mediators, we assessed signaling in freshly isolated MuSCs. Phospho-STAT3 was elevated in the influenza model (Figure 4G), and phospho-SMAD2/3 was elevated in both influenza and cachexia model (Figures 4H–I), consistent with engagement of TGFβ family ligands, including Myostatin and Activin A.

Muscle atrophy in cancer-cachexia involves upregulation of the catabolic ubiquitin ligases Atrogin-1 and MuRF1^37^, driven in part by Myostatin/Activin signalling. Blocking this axis has been associated with reversal of muscle wasting in cancer-cachexia^37,38^. We therefore administered soluble activin receptor type IIB (sActRIIb-Fc) to inhibit pro-atrophic function of activin in both pathological models^39^ (Figure 4J). In control mice, sActRIIb-Fc increased MuSC and FAP cell size, metabolism, and proliferation above baseline, showing functional activity (Figures S4 G-L)^40^. In pathological mice, sActRIIb-Fc attenuated weight loss in both influenza and cancer-cachexia models (Figures 4 K, L) and partially rescued MuSC size, metabolic activity, and proliferation (Figures 4 M-O), with a similar partial rescue in FAPs (Figures S4 M-S). These results indicate that the activin pathway is a significant contributor to G_Path_ in MuSCs and FAPs. However, quiescence-associated gene expression in MuSCs and FAPs was only partially rescued by sActRIIb-Fc (Figures S4P-S), suggesting that a substantial component of the G_Path_ transcriptional program reflects organismal sensing of systemic context, beyond local atrophic signals.

### Pathology-induced deregulated neural stem cell quiescence

To evaluate whether G_Path_ extends beyond skeletal muscle, we examined the effects of PR8, a non-neurotropic virus, and LLC1 tumour induction on brain quiescent (q) NSCs (Figure 5A). Neurogenic populations in the subependymal zones (SEZ) of control and diseased mice were phenotyped by flow cytometry at the same time points used for muscle analysis^30^. The pathological states did not alter neurogenic lineage composition (Figure S5A). Yet qNSCs showed reduced MitoTracker and TMRE signals and smaller cell size, paralleling MuSC findings (Figures 5 B, C), suggesting a common functional response of tissue-specific stem cells to distant pathology.

**Figure 5.**
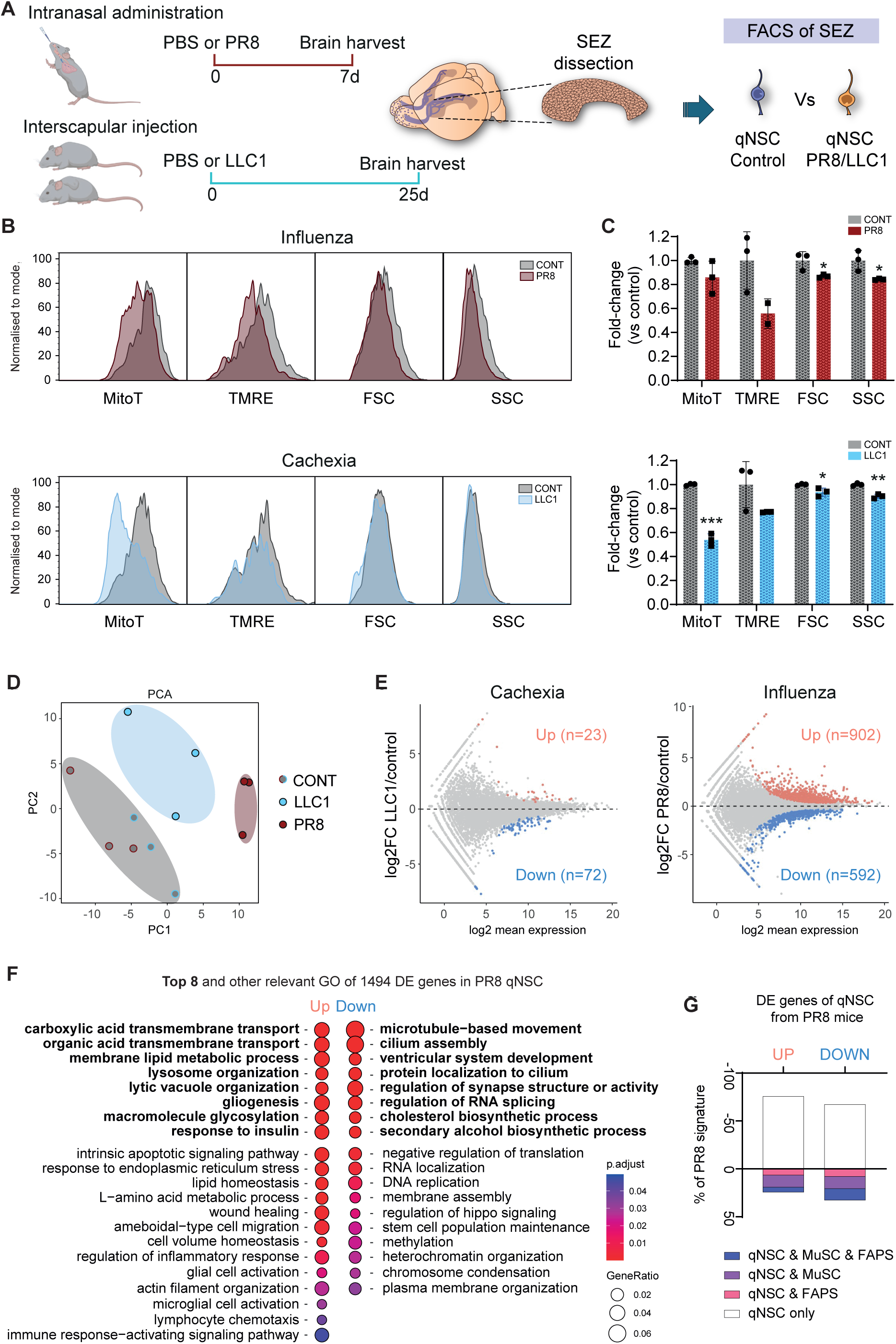
Perturbation of quiescence in NSCs by distant pathologies. **A)** Experimental design for isolation and analysis of NSCs from pathological mice. **B)** Histogram plots of MitoTracker (MitoT), TMRE, FSC and SSC in qNSC from PR8-infected (above) and LLC1-injected (below) mice, compared to controls. **C)** Quantifications of MitoT, TMRE, FSC and SSC, in qNSCs expressed as fold change relative to control (influenza, n=3/control and PR8, except TMRE where n=2 for PR8; cancer cachexia, n=3/control and LLC1). **D)** PCA plot of qNSC transcriptomes from control, PR8-infected, and LLC1-injected mice. **E)** MA plots showing the distribution and magnitude of DEGs in qNSCs from LLC1-injected (Left, up n=23, down n=72) and PR8-infected (Right, up n=902, down n=592) mice compared to control. **F)** GO categories of DEGs in qNSCs of PR8 *vs*. control samples. Top categories are highlighted in bold. **G)** Overlap of DEGs between qNSCs, MuSCs, and FAPs from PR8-infected mice, shown as percentage of the PR8 qNSC signature that is differentially expressed in each stem cell/progenitor population alone or in combination. This panel shows the proportion of the PR8 qNSC DEG signature that overlaps with PR8-regulated genes in MuSCs and/or FAPs. Error bars represent s.d.; two-sided unpaired *t*-test, *p <0.05; **p <0.01, ***p<0.001, ns, non-significant.

NSCs (quiescent qNSCs, primed pNSCs, and activated aNSCs) from both models were isolated by FACS^30^ and subjected to transcriptomic analysis. Principal component analysis showed distinct clustering of qNSC samples from control, PR8, and LLC1 cell populations (Figure 5D). The more acute PR8 model yielded substantially more DEGs than the more chronic LLC1 model (Figure 5E). In PR8 mice, the combined G1/S-G2/M gene score was specifically reduced in qNSCs and pNSCs, but not aNSCs (Figure S5B), suggesting dysregulation of cell cycle entry programs analogous to those observed in MuSCs. GO-category analysis of PR8 qNSCs revealed deregulation of immune, metabolic, extracellular matrix and cytoskeletal categories (Figure 5F), while in LLC1 mice, immune and metabolic categories dominated (Figure S5C). When qNSC transcriptomes were compared to those of MuSCs and FAPs the differentially expressed genes were largely tissue-specific with a subset of the PR8 qNSC signature also differentially expressed in MuSCs and/or FAPs (Figure 5G). Together with the immune-related GO categories detected in qNSCs and the inflammatory signatures observed in muscle progenitors this supports the notion that systemic inflammatory pathology affects multiple quiescent stem-cell compartments.

## DISCUSSION

The quiescent state identified in this study, termed G_Path_, provides insights into how systemic inflammation from distal pathologies alters stem- and progenitor-cell behaviour in tissues not directly affected by the primary insult. G_Path_ represents a paradoxical state in which hallmark regulators of quiescence are downregulated, any one of which would typically be expected to promote quiescence exit^2,3^, yet productive cell cycle entry does not occur. Instead, MuSCs display reduced cell size, diminished metabolic activity, and delayed activation following injury, leading to impaired regenerative performance. In this respect, G_Path_ is diametrically opposed to G_Alert_, which is induced by systemic injury signals and is associated with increased cell size, elevated metabolism and accelerated regenerative entry into the cell cycle^8,21^. The molecular signatures of G_Path_ are cell type-specific, reflecting the distinct regulatory networks governing G0 in different stem cell populations^4^. Despite this specificity, the core functional features of the state are shared across MuSCs, FAPs, and qNSCs in influenza and cancer-cachexia models, indicating that distal pathology can impose a common functional constraint across multiple tissue-resident stem-cell compartments.

A central mechanistic question raised by G_Path_ is where activation fails. Our data indicate that systemic pathology does not simply deepen canonical quiescence. In contrast to dormant post-mortem MuSCs^41^, G_Path_ is associated with erosion of quiescence-associated regulators and extracellular matrix programs that would normally accompany quiescence exit. This erosion is not explained by global transcriptional repression, as cell stress and immune transcripts are simultaneously upregulated. At the same time, cells do not promptly execute proliferation. By combining timed nucleotide incorporation, Cyclin D1, Ki67 kinetics, phospho-Rb analysis, and live imaging, we localise the dominant delay to a pre-S-phase interval. The major fraction of the added time required to reach the first mitosis accumulates before DNA synthesis begins, consistent with slowed transition from G0 into early G1 commitment rather than arrest after replication has started. The licensing-execution framework introduced in this study captures this uncoupling precisely: early activation-associated changes are engaged, yet the execution of productive proliferation is delayed.

This localisation has important mechanistic implications. The G0-to-early G1 transition is particularly sensitive to growth, biosynthetic capacity, and metabolic state. Exit from quiescence requires rapid increase in protein synthesis and cell growth to support cyclin accumulation and Rb-dependent restriction-point passage^2,42,43^. A delay concentrated before S phase is compatible with mechanisms that reduce anabolic drive, constrain translation, or delay CDK activation, without necessarily inducing a robust late-phase checkpoint response. In this context, the reduced mitochondrial output and smaller cell size observed in G_Path_ are not simply accompanying features - they are functionally positioned to influence commitment to early G1 progression. This helps explain why partial erosion of quiescence guardians does not immediately permit proliferation under systemic pathology. A decisive restraint operates at a downstream commitment step that must still be satisfied.

The signaling data further support this interpretation. Phosphorylation of STAT3 and SMAD2/3 is increased in G_Path_ stem cells. These data are best interpreted not as evidence for a single dominant cytokine, but as coordinated engagement of inhibitory signaling modules, an interpretation that is consistent with the complexity of the systemic inflammatory milieu. STAT3- and SMAD-dependent pathways are plausible candidates to contribute to delayed execution because they can modulate growth, induce cell-cycle inhibitory programs, and reshape metabolic state^44,45^. The modest magnitude of individual changes argues against a binary switch and instead supports a model in which distinct distal pathologies converge on a limited number of enforcement nodes that raise the threshold for early G1 commitment.

TNFα is a central inflammatory cytokine that can shape stem-cell responses in a compartment-specific manner, including by supporting HSC survival and myeloid regeneration during inflammatory stress^46^. More broadly, inflammatory exposure can leave durable transcriptional and epigenetic imprints in HSCs, with recent mouse and human studies identifying inflammation-associated HSC states linked to altered quiescence, restrained output, impaired self-renewal, and ageing-associated dysfunction^47,48^. These studies provide an important precedent for the idea that systemic inflammation can remodel stem-cell state beyond an acute activation response. In our influenza and cancer-cachexia models, TNFα is elevated and is sufficient to reproduce components of G_Path_, including reduced metabolic activity and diminished proliferation, consistent with its known capacity to suppress neural stem cell proliferation^36^. However, TNFα blockade alone is insufficient to rescue G_Path_, indicating that the phenotype cannot be explained by a single inflammatory mediator. Rather, G_Path_ likely reflects the integrated action of multiple systemic and local cues that together impose a restrained, pathology-associated state. The contribution of systemic inflammation to G_Path_ is further supported by its established role in age-related stem-cell dysfunction (“inflammaging”)^49^, raising the possibility that G_Path_ and inflammaging share overlapping enforcement mechanisms. G_Path_ may therefore reflect either an adaptive restraint imposed under systemic stress or a maladaptive state that compromises regenerative efficiency. In either case, it resembles a composite pathological state rather than the downstream output of an isolated cytokine pathway.

The epigenomic data provide an additional mechanistic dimension. Integration of RNA-seq and ATAC-seq reveals that distal pathology is associated with coordinated disruption of chromatin accessibility and gene expression programs linked to extracellular matrix organisation, inflammatory signaling, and metabolic homeostasis. G_Path_ is therefore not a transient transcriptional fluctuation but a state of altered regulatory competence. A recent study in a cachexia model also reported broad transcriptional changes in MuSCs, including an inflammatory signature, consistent with the view that distal cancer pathology can impose a non-homeostatic stem-cell state in skeletal muscle^50^. Our findings extend this concept beyond cachexia by showing that pathology-induced dysfunction is shared across multiple stem/progenitor compartments and can be kinetically localised to delayed pre-S-phase commitment, rather than framed primarily as a differentiation defect.

The concordant G_Path_ phenotype in MuSCs and FAPs has direct implications for regeneration. FAPs are major contributors to extracellular matrix remodeling and paracrine signaling during repair. Their delayed entry into the cell cycle is therefore expected to compromise the niche that supports MuSC expansion^19,20^. Regenerative impairment in pathological mice is thus likely to reflect both direct effects on myogenic stem cells and altered coordination within the broader regenerative unit. That qNSCs adopt related features extends this principle beyond muscle, suggesting that systemic pathological context can impose a comparable restraint across tissue-resident stem-cell populations in different organs.

Muscle atrophy contributes to G_Path_ but does not fully explain it. Blocking Activin/Myostatin signaling with sActRIIb-Fc partially rescues cell size, metabolism, and proliferation in MuSCs and FAPs, reinforcing the close relationship between myofibre integrity and stem/progenitor-cell state. The incomplete recovery of quiescence-associated gene expression indicates that a substantial part of G_Path_ reflects systemic organismal context rather than being solely secondary to local atrophy. This interpretation is consistent with the concurrent inflammatory signatures, coordinated STAT3/SMAD activation, and altered chromatin accessibility programs. The partial but significant rescue achieved with sActRIIb-Fc identifies the Activin/Myostatin axis as a therapeutically tractable entry point for improving stem/progenitor-cell function under pathological conditions.

In conclusion, this study identifies G_Path_ as a pathology-associated state in which erosion of canonical quiescence-associated regulators does not translate into timely proliferative entry. By localising the dominant delay to a pre-S-phase interval and placing it in the context of coordinated inflammatory signaling, metabolic suppression, and altered regulatory competence, this work provides mechanistic entry points to understand how systemic disease gates regeneration at a distance. Defining which enforcement nodes are necessary and sufficient to impose this execution delay, how distinct pathologies converge on them, and whether G_Path_ persists after resolution of the primary insult, will be key questions for future investigation.

## MATERIALS AND METHODS

### Mouse strain and maintenance

Animals were handled according to national and European Community guidelines, and protocols were approved by the Institut Pasteur ethics committee (CETEA) in France (APAFIS#28428-2020112616406667, APAFIS #58113-2025120116317246, 41051-2023022014207082, APAFIS #58745-2026011511011658 and APAFIS#28756-2020121713449344). In Hong Kong, animal experiments were approved by HKU Animal Ethics Committee (CULTR4149-16).

*Tg:Pax7-nGFP/B6*^51^ males of 2-3 months were used for experiments. Double homozygotes were crossed to B6D2F1 females to generate *Pax7^CreERT2+/^;R26^mT/mG/+^*^19,52^ mice to use for experiments. For FAP isolation after PR8-infection, 8 to 12 weeks old *PDGFRa^H2B-GFP/+^* males were used^53^.

### PR8 influenza virus preparation and mouse infection

A/Puerto Rico/8/34 (H1N1) (PR8) influenza virus was prepared by infection of embryonated chicken eggs (HK-PRP, Hong Kong) or by infection of MDCK cells (Institut Pasteur, Paris, France). The virus stock was quantified by plaque assay, aliquoted and stored at -80°C for later use. Following anaesthesia (Rompun®, Xylazine 10mg/Kg and Imalgen®, Ketamine, 100mg/Kg), mice were intranasally infected with 1000 plaque forming units (PFU) of virus in 30μl of inoculum. Control mice were given PBS as inoculum. Unless indicated, mice were killed 7 days (7 d) post-infection.

### Cancer-cachexia mouse model

Primary Lung Carcinoma Cells (LLC1; ATGC, CRL-1642) were cultured in Dulbecco’s Modified Eagle’s Medium (DMEM) high glucose with L-glutamine 4 mM (Gibco, 11965084), 10% fetal bovine serum (FBS) (Gibco, 10-437-028), 1% Penicillin/Streptomycin. Male mice aged 8 to 12 weeks old were randomised into a control tumour-free or a tumour-bearing group. In the tumour-bearing group, 2.5 × 10^6^ LLC1 cells in 250 μl PBS were injected subcutaneously, distally from the hindlimbs, in the fat pad of the interscapular area. Control mice were injected with 250 μl of PBS 1X. Unless indicated, mice were killed 25 days (25d) post-tumour cell injection.

### Tamoxifen injection

For measure of MuSC size *in vivo, Pax7^CreERT^*^2^*^/+^;R26^mT/mG/+^* mice were administered, by intraperitoneal injections (IP), 200µl of 20 mg/ml Tamoxifen daily for 4 days (Sigma, T5648), 7 days prior their use in experiments.

### Muscle injury

For muscle regeneration experiments, mice received an intramuscular injection of 1.2% BaCl_2_ in TA (50µl) or Gastrocnemius (70µl) muscles. For *in vivo* proliferation assays, both, TA and Gastrocnemius were injured, and mice were additionally given 100 µl of 2.5 mg/ml of EdU solution (Abcam, 146186) by IP, 8h and 4h prior to harvesting the muscles.

### MuSCs and FAPs isolation

MuSCs were isolated as described previously^54^. Briefly, hindlimb muscles were dissected, minced and digested, first in 10ml of 800U to 1,000U/ml of collagenase (Collagenase 2, Worthington) resuspended in HamF10 (Sigma), 10% horse serum (Gibco), 1% Penicillin/Streptomycin (Gibco) (F10-10%HS-1%P/S) for 90 mins at 37°C in a water bath with agitation. After a first wash with F10-10%HS-1%P/S, the cell suspension was spun 10 mins at 500g at 4°C. The tissue pellet was then incubated for 30 mins with 26U dispase (Gibco) and 3,000U collagenase in 20ml F10-10%HS-1%P/S at 37°C in a water bath with agitation. Following the enzymatic digestions, the cell suspension was mechanically passed 10 times through a syringe mounted with a 20^1/2^G needle to detach the MuSCs from the myofiber fragments and finally filtered through a 40µm cell strainer. Cells were pelleted at 500g for 10 mins at 4°C and resuspended in 2% HS-HamF10 prior to cell sorting. MuSCs were isolated using endogenous GFP expression from the *Tg:Pax7-nGFP* mice. FAPs were isolated based on Sca-1^+^, CD31^-^ (Biolegend, 108120, 102516) and CD45^-^ (BD bioscience #559864) receptor expression after antibody staining^18^ or based on GFP expression in *PDGFRα^H2B-GFP^*^/+^ mice. Cell isolations were performed using a MoFlow Legacy (Beckman Coulter) or an ARIA III (BD Bioscience) FACS. Cytometry data were analysed with FlowJo software. The list of antibodies is provided in Table S1.

### MuSCs and FAPs cell culture and EdU proliferation assays

For proliferation assays, MuSCs isolated by FACS were plated on Matrigel (1mg/ml, Corning 354248) coated LabTek chamber slide (ThermoScientific, 177402) for 30 min at 37°C and cultured in muscle growth medium [1:1 mix of Dulbecco’s modified Eagle’s medium (DMEM) and F12 (Gibco, 31331-028), 20% FBS (Gibco, 10437-028), 2% Ultroser (Sartorius, 15950-017), 1% Penicillin/Streptomycin (Gibco, 15140-122)^55^ at 3% O_2_, 5% CO_2_, 37°C for the indicated time. Isolated FAPs were plated on uncoated LabTek chamber slide and were grown on 20%FBS in DMEM (Gibco, 31966-021) with 1% Penicillin/Streptomycin at 3% O_2_, 5% CO_2_, 37°C for the indicated time. For quantifications of cell proliferation after quiescence exit, freshly FACS-isolated cells were plated in cell culture, then pulsed either once with 10^-7^M EdU (Abcam, 46186) 24 h after plating, or twice at 24 h and 36 h after plating or thrice at 24 h, 36 h and 44 h after plating. Cells were fixed with 4% paraformaldehyde (PFA, Electron Microscopy Sciences) in PBS, washed with PBS, and EdU was revealed with Click-iT reaction according to manufacturer instruction (Thermofisher). For EdU staining of *in vivo* cycling cells, cells isolated by FACS were plated on LabTek chamber slide previously treated for 2 h with 1mg/ml poly-D-lysine (Sigma, P6407) and washed extensively with distilled water. Once loaded in the LabTek chamber slide, cells were spun 2 min at 50g and fixed for 10 min with 4% PFA. For cell cycle execution experiments, freshly isolated MuSCs were plated and pulsed with 10^-6^ M for 2 h (between 18 h and 20h), or with 10^-7^ M for longer pulses ending at 34 h and 38 h time points.

### Time lapse videomicroscopy

To evaluate the time of the first division after activation, Pax7-nGFP^+^ MuSCs from PR8-infected mice were isolated by FACS and cultured on Matrigel coated 8 well slide (Ibidi, 80826) in growth medium. Cells were incubated for 22h in the incubator prior transfer to the incubated chamber of a Zeiss observer microscope set with 2% O_2_ and 5% CO_2_ at 37°C during the filming. Images were acquired with a 10X phase contrast objective every 10 mins using Zen (Blue edition) software (v2.5, Zeiss). Movies were processed with Fiji-ImageJ.

### Immunofluorescence on cells and muscle sections

For immunostaining, cells were fixed with 4% PFA for 10 mins at RT. Cells were washed three times in PBS, permeabilised in 0.5% Triton X-100 (Sigma, T8787) in PBS for 5 mins RT, washed again three times in PBS and blocked with 10% goat serum (Gibco, 16210072) in PBS. Cells were incubated with the indicated primary antibodies overnight at 4°C in PBS with 2% goat serum. After PBS washes, cells were incubated with secondary antibodies for 2 h at RT, washed three times in PBS and stained with Hoechst (Thermofisher, H1399).

For *in vivo* cell size measurements, TA muscles were dissected and fixed for 6 h in 1% PFA with 0.1% Triton in PBS, then washed intensively with PBS before overnight incubation in 20% sucrose in PBS. Samples were then embedded in OCT and frozen in liquid nitrogen cooled isopentane. 30µm longitudinal cryosections were permeabilised with 0.5% Triton in PBS for 20 min, blocked with 0.1% Triton, 20% goat serum in PBS, stained with anti-GFP antibody (anti-chick, Abcam) and revealed with anti-chick Alexa 488 Fab’2 IgG (Invitrogen). Images were taken on an LSM800 Zeiss confocal microscope. For myofibre area measurements or eMyHC staining, TA muscles were snap frozen in liquid nitrogen cooled isopentane. 10µm TA sections were stained after permeabilisation and blocking, with anti-laminin antibodies (Sigma, L9393) or eMyhC antibodies, revealed with anti-rabbit Fab’2 IgG (Invitrogen) or anti-mouse Alexa Fluor 555 Fab’2 IgG (Invitrogen) respectively. Images were taken on a Zeiss observer microscope.

### Image analysis

Nuclei were detected based on Hoechst staining. The numbers of nuclei positive for a specific nuclear marker were scored on a manually defined threshold. For cells grown on Labtech eight-well plates, images were quantified automatically or manually with the point counter tool in Fiji^56^ or with Q-Path software. Immunostaining on cells were scanned using LSM800 microscope (Zeiss) with ZEN software. Imaging of tissue sections was carried out on an LSM800 microscope. Figures were assembled InDesign (Adobe Systems).

### qRT-PCR

150K to 200K freshly isolated cells were isolated by FACS in 2% horse serum-HamF10, then spun for 15 min at 600g. The cell pellet was lysed in RLT buffer and RNA was extracted according to manufacturer instructions (microRNeasy, Qiagen, 74034) or with TRizol-based kit (Zymo Research, R2061). RNA was retrotranscribed with RNA superscript III according to manufacturer instructions (Invitrogen, 10368252). Quantitative PCR reactions were performed with SYBR green master mix (Roche, 04913914001) in an Applied biosciences machine. Data analysis was performed using the 2-ΔΔCT method^57^ and mRNA expression was normalised with HPRT and Rpl13. Results are expressed as 2-ΔΔCT fold change from averaged control values. The list of mouse primers is provided in Table S2.

### Western blot

500K to 800K freshly isolated MuSC cells from hindlimbs of individual mice were isolated in 2% HS-F10, spun for 15 min at 600g. The cell pellet was lysed in RIPA buffer (150mM NaCl, 50mM Tris pH8, 1mM EDTA, 1% Triton X100 (Sigma, T8787), 0.5% sodium deoxycholate, 0.1% SDS supplemented with 1X protease (Sigma, S8820) and phosphatase inhibitor cocktail (Roche, 4906845001) and kept on ice for 30 min. The homogenate was then centrifuged for 10 min at 3000g at 4°C. Proteins were loaded on precast 4%–15% polyacrylamide gels (Mini Protein TGX Stain-Free gels, Bio-Rad) and transferred to PVDF (Bio-Rad, 1704156) membrane with Trans-Blot® TurboTM Transfer system (Bio-Rad). The membrane was blocked with 5% milk or BSA (PAN-Biotech, P06-1391100) in Tris-Buffer Saline 0.2% Tween (Sigma, P9416) (TBS-T) for 1h at RT and probed with specific primary antibodies overnight at 4°C. After three washes in TBS-T, the membrane was incubated with HRP or fluorophore-conjugated secondary antibodies and revealed by chemiluminescence (Clarity Max Bio-Rad, 1705062) or fluorescence (Bio-Rad, Chemidoc MP) and detected using the ChemiDoc® Gel Imaging System. Densitometric analysis of the immunoblots was performed using Image Lab Software v.6.1.0 (Bio-Rad). For quantification, band intensities were normalised to the corresponding housekeeping protein on the same membrane. For phosphorylated proteins, the normalised phospho-protein signal was divided by the normalised total protein to generate a ratio.

### Elisa and Luminex

Blood was collected from cardiac puncture on sedated and heavily anesthetized mice at 7 days in PR8-infected mice and at 25 days in cancer-cachexia mice. Blood clot was obtained by incubating the whole blood at RT for 30 min. Serum was collected by removing the clot by centrifugation at 2000g for 20 min. Serum was aliquoted and stored at -80°C for later use. Custom 15 plex Luminex assay (LXSAMSM-15) was performed according to manufacturer instructions (R&D), except that reactions were performed on Curiox plates (Curiox Biosystems, 96-CC-BD-05). Measurements were performed on BioPlex200 Biorad machine. TNFα Quantikine Elisa kit (Bio-Techne, MTA00B) was used to measure TNFα in cancer-cachexia serum according to manufacturer instructions using a microplate reader Infinite M2000 (Tecan).

### Metabolic analysis

For SeaHorse analysis, 100K MuSCs and 200K FAPs were freshly isolated by FACS and plated on 96 well SeaHorse plates (Agilent; coated with matrigel for MuSCs) and with their respective growth medium. Cells were centrifuged at 50g for 4min and incubated overnight under 3% O_2_. Seahorse analysis was performed 12 h later according to manufacturer instruction (Agilent). Oxygen consumption rate (OCR) as an indicator of mitochondrial respiration^58^ was determined simultaneously by using an XF96e Analyzer. Briefly, before the SeaHorse assay, satellite cells were washed and kept in bicarbonate-free DMEM (SeaHorse Bioscience) supplemented with 1mM pyruvate, 2mM glutamine and 5mM glucose. The cells were incubated for 1h in a 37°C non-CO_2_ incubator. Mitochondrial respiration was monitored at basal state and after sequential injection of the mitochondrial modulators Oligomycin (3µM), FCCP (6µM) and Antimycin (2.5µM) that induce mitochondrial stress^58^. All chemicals were purchased from Sigma. After the assay, cells were lysed in RIPA buffer, total protein content was quantified by BCA assay and the value was used for normalisation of the OCR values in the Seahorse experiment. For mitochondrial staining, fraction of cell pellet from hindlimb muscle digestion was incubated with 200nM of Deep Red MitoTracker (Life Technologies, M22426) and/or 1µM TMRE (tetramethylrhodamine, ethyl ester, T669, ThermoFisher) staining solution in HamF10 for 30 min at 37°C, then washed with 2% HS-F10 and analysed on FACS ARIA III.

### TNFα and anti-TNFα treatment

*Tg:Pax7nGFP/+* mice were administrated with 5µg of mouse TNFα (Peprotech, 315-01A) by IP injections for 4 consecutive days. Controls were injected with 0.9% NaCl. To block TNFα activity, PR8 infected mice (d0) received six IP injections of anti-TNFα antibodies (AbLab, Clone XT3.11, 21-0074-96) one day prior infection (d-1) and at d1, d3, d4, d5 and d6 after infection. Controls received isotype control antibodies (AbLab, anti-mouse IgG1 isotype control, 21-0045-10) on the same days. Hindlimb muscles were harvested 7 days after infection (d7).

### Blocking Activin signaling

To block Activin function, mice were administered blocking antibodies, corresponding to fusion of the soluble Activin receptor II and a Fc-fragment (sActRIIb-Fc), kindly provided by Olli Ritvos. sActRIIb-Fc was administered by IP injection to mice. PR8 infected mice, received sActRIIb-Fc (PR8 + sActRIIb-Fc) or 0.9% NaCl injections (PR8). injections were performed one day prior infection (d-1), 3 days post infection (d3) and euthanized at day 6 (d6). Control mice received PBS instead of PR8 virus and no sActRIIb-Fc (CONT). In cancer-cachexia mice, the activin injections were performed at d7, d12, d17 and d22 after LLC1 cell injection, and euthanized at d25. A set of mice received only the 4 injections of sActRIIb-Fc (sActRIIb-Fc).

### FACS analysis of SEZ and NSC isolation

The SEZ from control, PR8 and LLC1 mice were dissected, digested and stained for FACS analysis as previously described^36^. Briefly, dissected SEZ were minced and digested in a GentleMACS using the NTDK (T) Kit (Miltenyi). 40 µm-filtered samples were then stained with the antibody mix accordingly for the analysis of the entire neurogenic lineage. 200nM of Deep Red MitoTracker (M22426, Life Technologies) or 1µM TMRE (tetramethylrhodamine, ethyl ester, T669, ThermoFisher) were included in the antibody mix and incubated for 30 min on ice. Samples were analysed using a FACS ARIA III (BD Bioscience) and between 2000 and 10000 NSCs were isolated in RLT Plus buffer (Qiagen) for bulk RNAseq as previously described^36^.

### scRNA-seq

scRNA-seq on MuSCs was performed as described^59^. Briefly, MuSCs were isolated on BD FACSAria III based on GFP fluorescence and cell viability from *Tg:Pax7-nGFP* mice. Freshly isolated MuSCs were manually counted using a hemocytometer and immediately processed for scRNA-seq. Before scRNA-seq, RNA integrity was assessed using Agilent Bioanalyzer 2100 to validate the isolation protocol (RIN>8 was considered acceptable). 10X Genomics Chromium microfluidic chips were loaded with around 9000 cells and cDNA libraries were generated following the manufacturer’s protocol. Concentrations and fragment sizes were determined using Agilent Bioanalyzer and Invitrogen Qubit. cDNA libraries were sequenced using NextSeq 500 and High Output v2.5 (75 cycles) kits. Count matrices were subsequently generated following 10X Genomics Cell Ranger pipeline. After normalisation and quality control, we obtained an average of 5792±1415 cells/condition. Bioinformatic analyses were performed using Seurat as described previously^59^. Differentially expressed genes between LLC1 TA cells and TA control cells were performed using MAST, as implemented in the Seurat FindMarkers function with default parameters. Genes with a corrected p-value below 0.05 and an absolute avg_Log2FC greater than 0.25 were considered as significant.

### Bulk RNA-seq

RNA-seq on Pax7-nGFP^+^ MuSCs from hindlimbs and gastrocnemius and FAPs (CD45^-^CD31^-^Sca1^+^) from hindlimbs was performed using the Smart-seq2 protocol^60^. Briefly, RNA was extracted from the FACS-sorted cells using the NucleoSpin RNA XS kit following the manufacturer’s instructions (Macherey-Nagel, 740902.250). RNA concentrations were determined using the Qubit RNA HS Assay Kit (Thermo Fisher Scientific, Q32855) on a Qubit 3.0 Fluorometer (Life Technologies). RNA was reverse transcribed into cDNA with the SuperScript II Reverse Transcriptase (Thermo Fisher Scientific) followed by cDNA pre-amplification using the KAPA HiFi HotStart ReadyMix (Kapa Biosystems, KK2602) with 12 PCR cycles. cDNA concentrations were determined using the Qubit dsDNA HS Assay Kit (Thermo Fisher Scientific, Q32854), and the cDNA size distribution was measured by Fragment Analyzer with the DNF-474 HS NGS Fragment Kit (Agilent). Subsequent tagmentation-based library generation was conducted using Tn5 transposome from the TruePrep DNA Library Prep Kit V2 for Illumina (Vazyme) for tagmentation, followed by an additional round of amplification using the KAPA HiFi PCR Kit (Kapa Biosystems, KK2102) with 12 PCR cycles. cDNA purification and size selection (200-500bp) were performed using AmPure XP beads (Beckman Coulter, A63881). The concentration and size distribution were further determined by the Qubit dsDNA HS kit and Fragment Analyzer, respectively. Libraries of samples were pooled and converted into MGI-compatible format using the MGIEasy Universal Library Conversion Kit (App-A) (MGI, 1000004155) followed by paired-end sequencing on the MGI DNBSEQ-G400 sequencer.

### RNA-seq Processing and Analysis

The Fastq files generated by the sequencer were aligned to the mm10 genome using Hisat2 (v2.0.1) for PR8 MuSCs and STAR (Spliced Transcripts Alignment to a Reference) (v2.7.11a) for PR8 FAPs, respectively. The aligned reads were counted with annotation of Gencode vM25, using Stringtie (v2.1.2) for PR8 MuSCs and RSEM (v1.3.3) for PR8 FAPs. The raw counts were normalised and tested with DESeq2 (v1.42.0) for differentially expressed gene analysis.

### GO term enrichment analysis

For each pair of cell type and condition, significantly enriched GO terms, as available in the org.Mm.eg.db R package, were determined using the clusterProfiler R package. To limit redundancy between GO terms, enrichment results were then simplified by applying the simplify function and a cutoff of 0.5. Graphical representations of the outputs were generated using the enrichplot R package. Venn diagrams were made using the vennCounts and vennDiagram function from the limma R package. GO term enrichment analysis presented are from hindlimbs MuSCs RNAseq.

### Bulk ATAC-seq

ATAC-seq on Pax7-nGFP^+^ MuSCs and FAPs (CD45^-^CD31^-^Sca1^+^) from hindlimb muscles were processed immediately after FACS. Cells were lysed with lysis buffer and tagmented using Tn5 transposome (TruePrep DNA Library Prep Kit V2 for Illumina, Vazyme). Tagmented DNA was purified with MiniElute Reaction Cleanup Kit (Qiagen) and pre-amplified using the KAPA HiFi PCR Kit (Kapa Biosystems, KK2102) with 5 PCR cycles. A qPCR reaction was conducted with 5µl of 1:100 diluted pre-amplified DNA (LightCycler 480 SYBR Green I, Roche) to determine the cycle number in the subsequent library amplification. The library was further amplified for a cycle number corresponding to 1/3 of the maximum fluorescent intensity. DNA purification and size selection (200-500bp) were performed using AmPure XP beads (Beckman Coulter, A63881). The concentration and size distribution were determined by the Qubit dsDNA HS kit and Fragment Analyzer, respectively. Libraries were pooled and converted into MGI-compatible format using the MGIEasy Universal Library Conversion Kit (App-A) (MGI, 1000004155) followed by paired-end sequencing on the DNBSEQ-T7 sequencer.

### ATAC-seq processing and analysis

The Fastq files were aligned to the mm10 genome using Bowtie2 (v2.5.2). Post-alignment filtering was performed to remove duplicated reads and mitochondrial mapped reads using Picard (v3.1.1). Peak calling was performed using MACS3 (v3.0.0). Differential binding analysis, including consensus peak calling and normalization, was performed using DiffBind (with DESeq2) (v.3.12.0). Annotation and GO (gene ontology) analysis of the differentially accessible regions were conducted using GREAT (Genomic Regions Enrichment of Annotations Tools, v4.0.4) with default parameters (Basal plus extension: 5.0 kb upstream and 1.0 kb downstream, up to 1000.0 kb max extension).

### Data analysis and statistics

Heatmaps for cell cycle and oxidative phosphorylation pathways were generated using genes detected previously as differentially expressed in transcriptional analysis of MuSCs from influenza and cancer cachexia models.

Data analysis, statistics, and visualisations were performed using Prism (Graphpad Software), or using R^61^ and the package ggplot2^62^. Tests are described in the figure legends.

## RESOURCE AVAILABILITY

### Data and code availability

The code that was used in this study will be available on GitHub upon publication. RNA-seq and ATAC-seq data have been deposited on GEO. DESeq2 files from MuSCs (Table S3, Table S4 and Table S5), FAPs (Table S6) and NSCs (Table S7) RNA-seq are provided in supplementary information.

## ACKNOWLEDGEMENTS

We acknowledge funding support from the Institut Pasteur (PTR 291-20), Agence Nationale de la Recherche (Laboratoire d’Excellence Revive, Investissement d’Avenir; ANR-10-LABX-73 to ST), European Research Council (Advanced Research Grant #101055234 to ST), La Fondation ARC pour la Recherche sur le Cancer (PGA1 RF20190208619) and the Centre National de la Recherche Scientifique. DDG and MM were supported by a Fellowship from La Fondation ARC pour la Recherche sur le Cancer (PDF2017120674 and ARCPOST-DOC2025010009305, respectively). We gratefully acknowledge Olli Ritvos (Department of Bacteriology and Immunology, Helsinki, Finland) for providing sActRIIb-Fc, and Damien Freyssenet and Rémi Mounier for advice. We would like to thank the Cytometry Platform (C2RT, Institut Pasteur). This work was supported by research grants from the Hong Kong Research Grant Council (RFS2425-6S01, GRF16100322, GRF16101524, HLCA/M-604/23 and T13-602/21N to THC), Croucher Foundation (CAS24SC02 to THC), Hong Kong Epigenome Project (Lo Ka Chung Charitable Foundation to THC), and in part by the Innovation and Technology Commission (ITCPD/17-9 to THC) and Hong Kong Center for Neurodegenerative Diseases, InnoHK, HKSAR, China. We acknowledge the Biosciences Central Research Facility of the Hong Kong University of Science and Technology to support the work in the genomics core.

## AUTHOR CONTRIBUTIONS

Conceptualisation: BGM, DDG, ST, IF, THC. Methodology: BGM and DDG designed and performed most experiments; MM, PD, TM, LA performed experiments; VL, performed the scRNA-seq analysis; BGM, GB, IF designed and performed NSCs experiments; AJP performed the NSCs RNA-seq analysis, ITCC, JL, GJH, performed the FAPs RNA-seq experiments and analysis. ACS, SWL, THC helped on experiments and FACS in HK. RF, LP, SP and NN provided PR8 virus. Resources: BGM, IF, ST, THC; Writing – original draft preparation: BGM; DDG; ST; Writing, review and editing: BGM, DDG, MM, PD, VL, GB, AJP, ITCC, JL, GJH, RB, IF, THC, ST; Supervision: BGM, ST; Funding acquisition: BGM, IF, THC, ST.

## DECLARATION OF GENERATIVE AI AND AI-ASSISTED TECHNOLOGIES

During the preparation of this work, the authors used and AI-assisted tool via LibreChat to improve readability of selected text. The authors reviewed and edited all AI-assisted output and take full responsibility for the content of the publication.

## SUPPLEMENTAL INFORMATION INDEX

Figures S1-S5 and their legends.

Table S1.

Table S2.

Table S3.

Table S4.

Table S5.

Table S6.

Table S7.

## ABBREVIATIONS

ATP: Adenosine triphosphate
BaCl_2_: Barium chloride
CalcR: Calcitonin receptor
CO_2_: Carbon dioxide
Col5a3: Collagen type-5 alpha3
CONT: Control
DEG: Differentially Expressed Gene
DMEM: Dulbecco’s Modified Eagle medium
dpi: days post-injury
EdU: 5-Ethynyl-2’-deoxyuridine
eMyHC: embryonic myosin heavy chain
FACS: Fluorescence Activated Cell Sorting
FAPs: Fibro-adipogenic progenitors
FBS: Foetal bovine serum
FSC: Forward scatter
GAS: Gastrocnemius
GO: Gene Ontology
G_Path_: G_0_ pathology
GS: Goat Serum
Hind: Hindlimb
HK: Hong Kong
HS: Horse Serum
HSCs: hematopoietic stem cells
IP: Intraperitoneal
LLC1: Lewis Lung carcinoma cells
mGFP: membrane-Green Fluorescent Protein
MitoT: MitoTracker
MuSC: Muscle Stem Cell
NaCl: Sodium chloride
NSCs: Neural stem cells
qNSCs: quiescent neural stem cells
O_2_: Oxygen
OCR: Oxygen consumption rate
Oxphos: Oxidative phosphorylation
Rb: Retinoblastoma
PBS: Phosphate Buffered Saline
PDGFRa: Platelet-derived growth factor receptor alpha
RLT: RNA lysis buffer
qRT-PCR: Quantitative reverse transcription polymerase Chain Reaction
PFA: Paraformaldehyde
PFU: Plaque forming unit
P/S: Penicillin streptomycin
RNA-seq: Ribonucleic Acid Sequencing
RT: Room Temperature
scRNA-seq: single cell Ribonucleic Acid Sequencing
sActRIIb: soluble activin receptor type IIb
SRC: spare respiratory capacity
TA: Tibialis anterior
TAM: Tamoxifen
TMRE: Tetramethylrhodamine ethyl ester
TNFα: Tumour necrosis factor alpha
w/o: without

