## Supplemental Figures for "Systemic Pathologies Induce a Distinct Quiescent State in Tissue-Resident Stem Cells"

Co-corresponding authors: shahragim.tajbakhsh@pasteur.fr
barbara.gayraud-morel@pasteur.fr


**The PDF file includes:**

Figures. S1 to S5

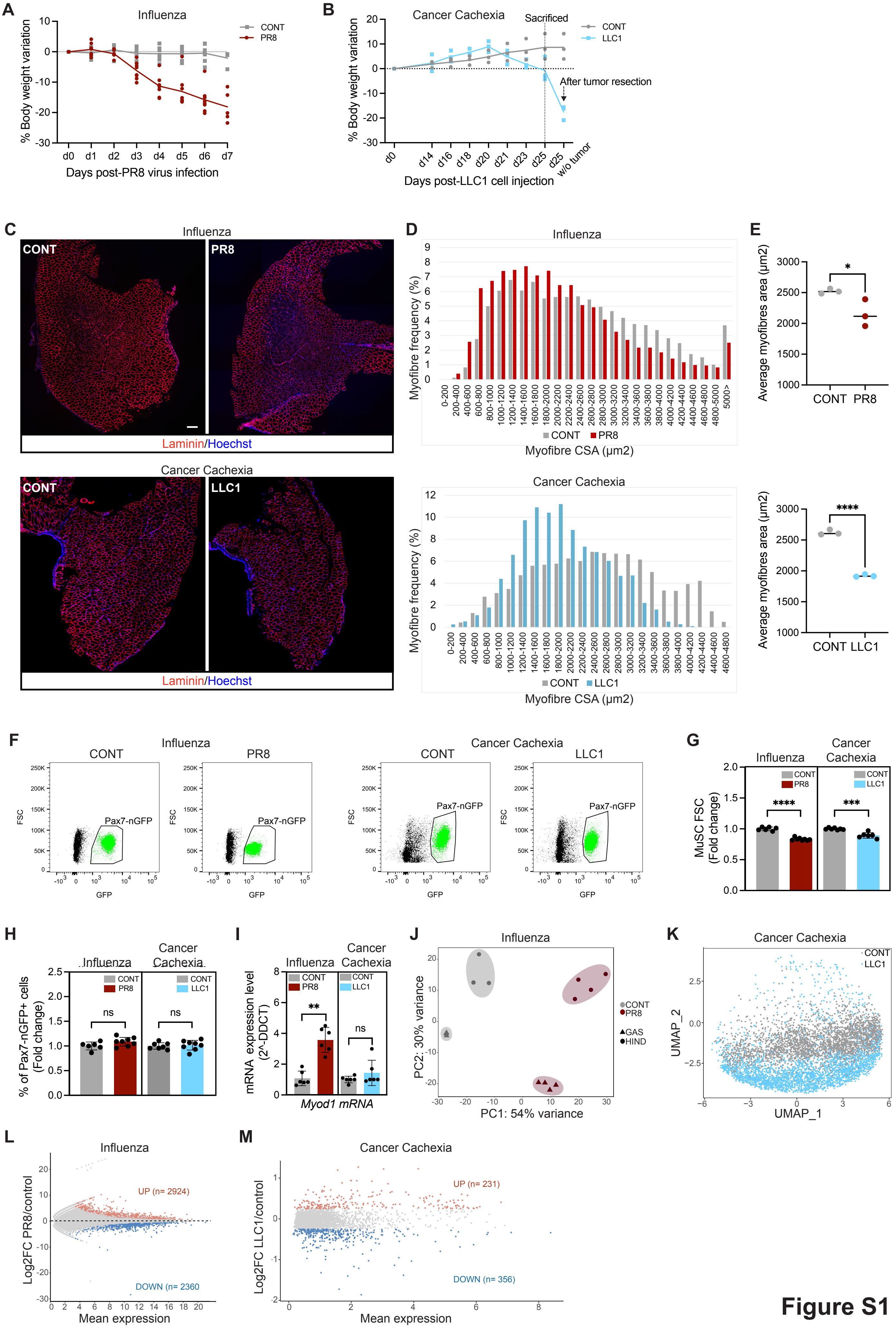

A
Influenza
% Body weight variation
10
0
-10
-20
-30
d0 d1 d2 d3 d4 d5 d6 d7
Days post-PR8 virus infection
CONT
PR8
B
Cancer Cachexia
% Body weight variation
20
10
0
-10
-20
-30
d0 d14 d16 d18 d20 d21 d23 d25 d25 w/o tumor
Days post-LLC1 cell injection
Sacrificed
After tumor resection
CONT
LLC1
C
Influenza
CONT
PR8
Laminin/Hoechst
Cancer Cachexia
CONT
LLC1
Laminin/Hoechst
D
Influenza
Myofibre frequency (%)
9
8
7
6
5
4
3
2
1
0
0-200
200-400
400-600
600-800
800-1000
1000-1200
1200-1400
1400-1600
1600-1800
1800-2000
2000-2200
2200-2400
2400-2600
2600-2800
2800-3000
3000-3200
3200-3400
3400-3600
3600-3800
3800-4000
4000-4200
4200-4400
4400-4600
4600-4800
4800-5000
5000>
CONT
PR8
Myofibre CSA (µm2)
Cancer Cachexia
Myofibre frequency (%)
12
10
8
6
4
2
0
0-200
200-400
400-600
600-800
800-1000
1000-1200
1200-1400
1400-1600
1600-1800
1800-2000
2000-2200
2200-2400
2400-2600
2600-2800
2800-3000
3000-3200
3200-3400
3400-3600
3600-3800
3800-4000
4000-4200
4200-4400
4400-4600
4600-4800
CONT
LLC1
Myofibre CSA (µm2)
E
Average myofibres area (µm2)
3000
2500
2000
1500
1000
*
CONT PR8
Average myofibres area (µm2)
3000
2500
2000
1500
1000
****
CONT LLC1
F
Influenza
CONT
PR8
Cancer Cachexia
CONT
LLC1
FSC
250K
200K
150K
100K
50K
0
Pax7-nGFP
$-10^3$ 0 $10^3$ $10^4$ $10^5$
GFP
G
Influenza
Cancer Cachexia
MuSC FSC (Fold change)
2.0
1.5
1.0
0.5
0.0
CONT
PR8
CONT
LLC1
****
***
H
Influenza
Cancer Cachexia
% of Pax7-nGFP+ cells (Fold change)
2.5
2.0
1.5
1.0
0.5
0.0
CONT
PR8
CONT
LLC1
ns
ns
I
Influenza
Cancer Cachexia
mRNA expression level (2^-DDCT)
8
6
4
2
0
CONT
PR8
CONT
LLC1
**
ns
Myod1 mRNA
J
Influenza
PC2: 30% variance
20
10
0
-10
-20
-30 -20 -10 0 10 20 30
PC1: 54% variance
CONT
PR8
GAS
HIND
K
Cancer Cachexia
UMAP_2
2.5
0.0
−2.5
−6 −3 0 3 6
UMAP_1
CONT
LLC1
L
Influenza
Log2FC PR8/control
20
10
0
-10
-20
-30
0 2 4 6 8 10 12 14 16 18 20
Mean expression
UP (n= 2924)
DOWN (n= 2360
M
Cancer Cachexia
Log2FC LLC1/control
1
0
-1
-2
0 2 4 6 8
Mean expression
UP (n= 231)
DOWN (n= 356)


**Figure S1**

**Figure S1. Perturbations of homeostatic MuSCs in influenza infected or cancer cachexia mice.**

**A)** Representative curve showing percentage of weight variation in mice receiving PBS or infected with PR8. Mice intranasally infected with 1000 pfu of PR8 virus exhibited approximately 20-25% body weight loss (n=5).

**B)** Representative curve showing percentage of weight variation in mice receiving PBS or injected with $2.5x10^6$ LLC1 cells. Final weight loss was calculated after tumour removal. LLC1-bearing mice lost approximately 10 to 20 % of their body weight over 25 days (n=3/ influenza and cancer-cachexia).

**C)** Representative cross-section of TA muscle showing laminin (red) and Hoechst (blue) immunostaining in influenza (top panel) and cancer-cachexia (bottom panel) mice. Bar, 200µm.

**D)** Histogram showing relative frequency distribution of myofibre cross section area (n=3 mice/influenza and cancer cachexia).

**E)** Average cross-sectional area of TA myofibres (n=3 mice/influenza and cancer cachexia).

**F)** Representative FACS plot of Pax7-nGFP$^+$ cells based on FSC and GFP fluorescence signals.

**G)** Measurement of Pax7-nGFP$^+$ MuSCs size using FACS FSC signal (influenza, n=6 control and n=8 PR8; cancer cachexia, n=7 control and n=6 LLC1, data from 2 independent experiments).

**H)** Percentage of Pax7-nGFP$^+$ MuSCs in hindlimb muscles quantified by FACS (n=6-8 /influenza and cancer-cachexia, data from 2 independent experiments).

**I)** Quantification by qRT-PCR of *Myod1* transcripts expressed in freshly isolated Pax7-nGFP$^+$ MuSCs (n=6/influenza and cancer-cachexia).

**J)** PCA plot of freshly isolated MuSCs. For influenza, bulk RNAseq was performed from whole hindlimb (Hind) and gastrocnemius muscles (GAS) isolated Pax7-nGFP$^+$ MuSCs (n=2-3 control and n=4 PR8).

**K)** UMAP of sc-RNAseq data of freshly isolated Pax7-nGFP$^+$ MuSCs from TA of control and LLC1 injected mice.

**L)** MA plot depicting scattering of DEGs between hindlimb MuSCs from control and PR8-infected mice.

**M)** MA plot depicting scattering of DEGs between MuSCs from control and LLC1-injected mice.

Error bars represent s.d.; two-sided unpaired *t*-test, $*p < 0.05$; $**p < 0.01$, $***p < 0.001$, $****p < 0.0001$, ns, non-significant.

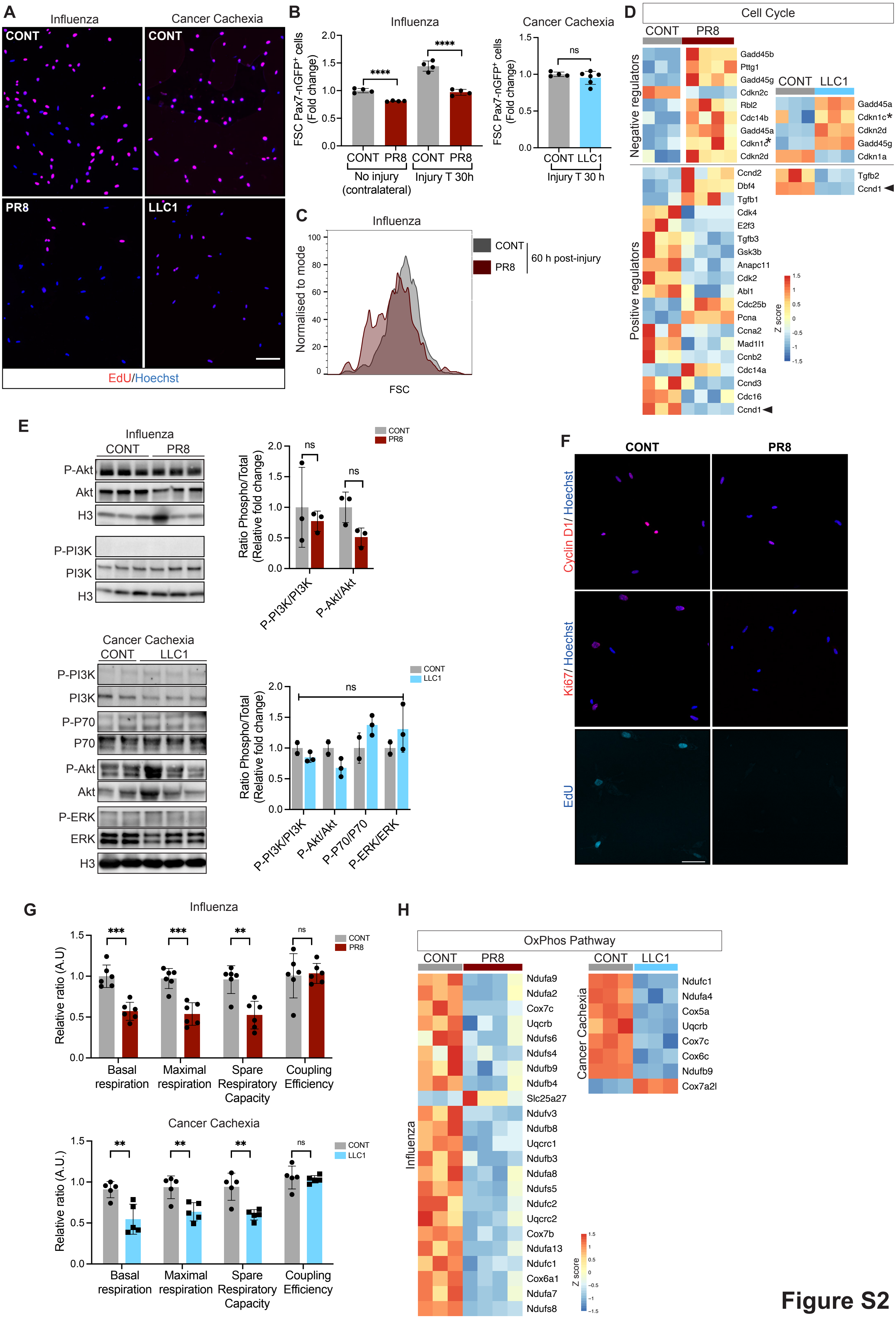

A
Influenza
Cancer Cachexia
CONT
CONT
PR8
LLC1
EdU/Hoechst
B
Influenza
FSC Pax7-nGFP⁺ cells (Fold change)
2.0
1.5
1.0
0.5
0.0
****
****
CONT PR8 CONT PR8
No injury (contralateral)
Injury T 30h
Cancer Cachexia
FSC Pax7-nGFP⁺ cells (Fold change)
1.5
1.0
0.5
0.0
ns
CONT LLC1
Injury T 30 h
C
Influenza
Normalised to mode
100
80
60
40
20
0
FSC
CONT
PR8
60 h post-injury
D
Cell Cycle
CONT PR8
Negative regulators
Gadd45b
Pttg1
Gadd45g
Cdkn2c
Rbl2
Cdc14b
Gadd45a
Cdkn1c*
Cdkn2d
CONT LLC1
Gadd45a
Cdkn1c*
Cdkn2d
Gadd45g
Cdkn1a
Positive regulators
Ccnd2
Dbf4
Tgfb1
Cdk4
E2f3
Tgfb3
Gsk3b
Anapc11
Cdk2
Abl1
Cdc25b
Pcna
Ccna2
Mad1l1
Ccnb2
Cdc14a
Ccnd3
Cdc16
Ccnd1
Tgfb2
Ccnd1
Z score
1.5
1
0.5
0
-0.5
-1
-1.5
E
Influenza
CONT PR8
P-Akt
Akt
H3
P-PI3K
PI3K
H3
Ratio Phospho/Total (Relative fold change)
2.0
1.5
1.0
0.5
0.0
ns
ns
P-PI3K/PI3K
P-Akt/Akt
CONT
PR8
Cancer Cachexia
CONT LLC1
P-PI3K
PI3K
P-P70
P70
P-Akt
Akt
P-ERK
ERK
H3
Ratio Phospho/Total (Relative fold change)
2.0
1.5
1.0
0.5
0.0
ns
P-PI3K/PI3K
P-Akt/Akt
P-P70/P70
P-ERK/ERK
CONT
LLC1
F
CONT
PR8
Cyclin D1/ Hoechst
Ki67/ Hoechst
EdU
G
Influenza
Relative ratio (A.U)
1.5
1.0
0.5
0.0
***
***
**
ns
Basal respiration
Maximal respiration
Spare Respiratory Capacity
Coupling Efficiency
CONT
PR8
Cancer Cachexia
Relative ratio (A.U.)
1.5
1.0
0.5
0.0
**
**
**
ns
Basal respiration
Maximal respiration
Spare Respiratory Capacity
Coupling Efficiency
CONT
LLC1
H
OxPhos Pathway
CONT PR8
Influenza
Ndufa9
Ndufa2
Cox7c
Uqcrb
Ndufs6
Ndufs4
Ndufb9
Ndufb4
Slc25a27
Ndufv3
Ndufb8
Uqcrc1
Ndufb3
Ndufa8
Ndufs5
Ndufc2
Uqcrc2
Cox7b
Ndufa13
Ndufc1
Cox6a1
Ndufa7
Ndufs8
CONT LLC1
Cancer Cachexia
Ndufc1
Ndufa4
Cox5a
Uqcrb
Cox7c
Cox6c
Ndufb9
Cox7a2l
Z score
1.5
1
0.5
0
−0.5
−1
−1.5


**Figure S2**

**Figure S2. Proliferation and metabolic dysregulations of MuSCS in pathology models.**

**A)** Representative images of 44h *in vitro* EdU labelling (magenta) in hindlimb MuSCs. Nuclei were stained by Hoechst (blue).

**B)** Quantification of MuSC size based on FACS FSC signal in 30 h injured and uninjured contralateral (No injury) muscles, (influenza, n=4/control and PR8; cancer-cachexia, n=4 control and n=6 LLC1). Values were normalised to average MuSC size of uninjured controls.

**C)** Representative histogram of MuSCs size, using FACS FSC signal 60h after muscle injury in influenza mice.

**D)** Heat maps of DEGs representing positive and negative regulators of cell cycle in influenza and cancer cachexia models.

**E)** Western blot analysis from hindlimb Pax7-$nGFP^+$ MuSCs (Influenza, n=3/control and PR8; cancer-cachexia, n=2 control; n=3 LLC1). Total protein and phosphorylated protein levels were normalised to H3 protein levels. Graphs represent normalised ratio of each phosphorylated protein to respective total protein levels (bottom).

**F)** Representative images of 38 h plated MuSCs stained with Cyclin D1 or Ki67or EdU. Nuclei were stained by Hoechst (blue).

**G)** Seahorse extracellular flux quantification of basal and maximal respiration, spare respiratory capacity and coupling efficiency in MuSCs (Influenza n=6/control and PR8; cancer-cachexia, n=5/control and LLC1, combined data from two independent experiments).

**H)** Heat map of DEGs involved in the oxidative phosphorylation (OxPhos) pathway in influenza and cancer cachexia models.

Error bars represent s.d.; two-sided unpaired *t*-test, *p $<0.05$; **p $<0.01$, ***p$<0.001$, ****p$<0.0001$, ns, non-significant. Bars, 100μm.

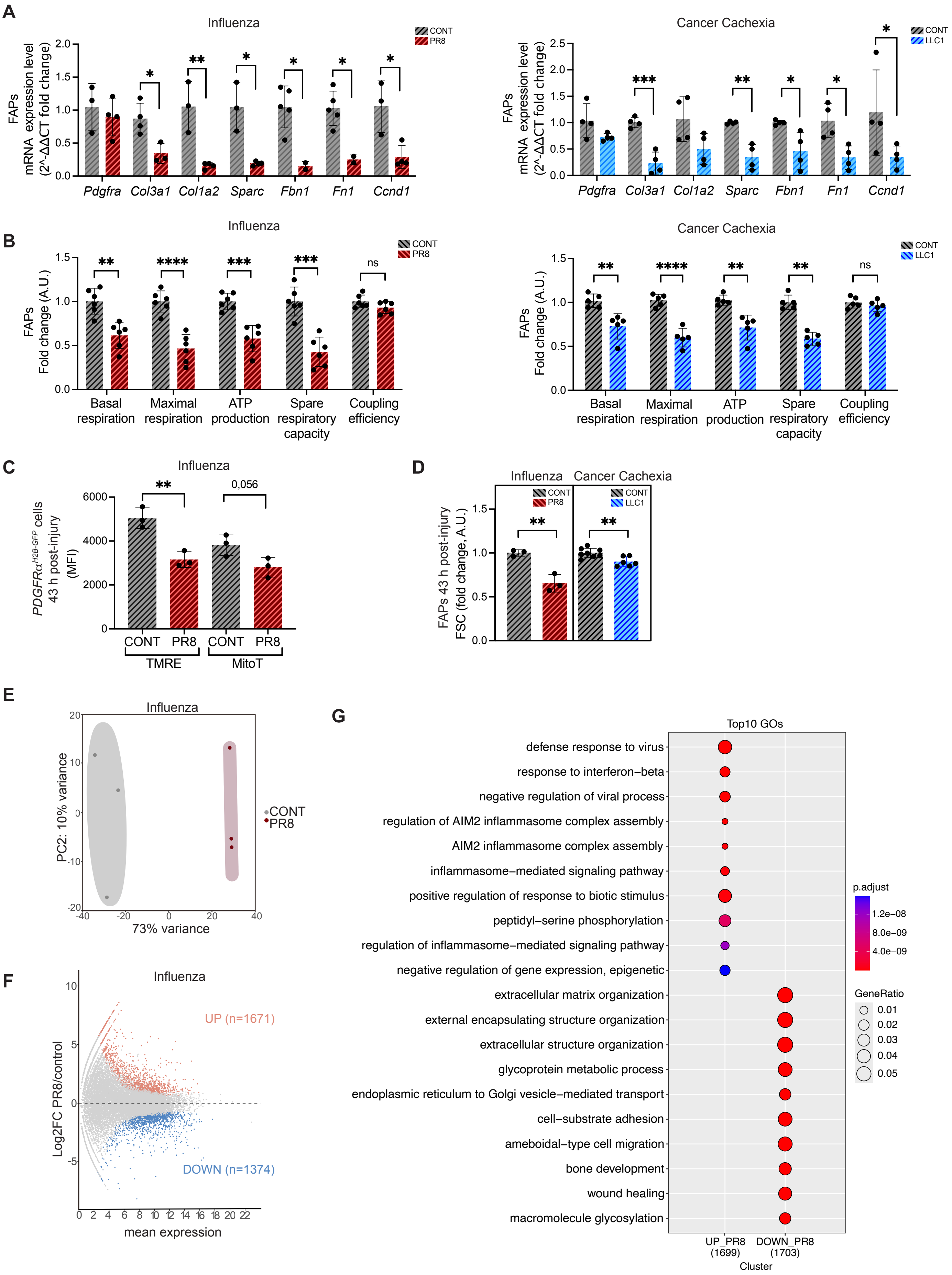

A
Influenza
CONT
PR8
FAPs
mRNA expression level
(2^-ΔΔCT fold change)
2.0
1.5
1.0
0.5
0.0
*
**
*
*
*
*
Pdgfra
Col3a1
Col1a2
Sparc
Fbn1
Fn1
Ccnd1
Cancer Cachexia
CONT
LLC1
FAPs
mRNA expression level
(2^-ΔΔCT fold change)
2.5
2.0
1.5
1.0
0.5
0.0
***
**
*
*
*
Pdgfra
Col3a1
Col1a2
Sparc
Fbn1
Fn1
Ccnd1
B
Influenza
CONT
PR8
FAPs
Fold change (A.U.)
1.5
1.0
0.5
0.0
**
****
***
***
ns
Basal respiration
Maximal respiration
ATP production
Spare respiratory capacity
Coupling efficiency
Cancer Cachexia
CONT
LLC1
FAPs
Fold change (A.U.)
1.5
1.0
0.5
0.0
**
****
**
**
ns
Basal respiration
Maximal respiration
ATP production
Spare respiratory capacity
Coupling efficiency
C
Influenza
$PDGFR\alpha^{H2B\text{-}GFP}$ cells
43 h post-injury
(MFI)
6000
4000
2000
0
**
0,056
CONT
PR8
CONT
PR8
TMRE
MitoT
D
Influenza
CONT
PR8
Cancer Cachexia
CONT
LLC1
FAPs 43 h post-injury
FSC (fold change, A.U.)
1.5
1.0
0.5
0.0
**
**
E
Influenza
PC2: 10% variance
20
10
0
-10
-20
-40
-20
0
20
40
73% variance
CONT
PR8
F
Influenza
Log2FC PR8/control
10
5
0
-5
UP (n=1671)
DOWN (n=1374)
0 2 4 6 8 10 12 14 16 18 20 22
mean expression
G
Top10 GOs
defense response to virus
response to interferon−beta
negative regulation of viral process
regulation of AIM2 inflammasome complex assembly
AIM2 inflammasome complex assembly
inflammasome−mediated signaling pathway
positive regulation of response to biotic stimulus
peptidyl−serine phosphorylation
regulation of inflammasome−mediated signaling pathway
negative regulation of gene expression, epigenetic
extracellular matrix organization
external encapsulating structure organization
extracellular structure organization
glycoprotein metabolic process
endoplasmic reticulum to Golgi vesicle−mediated transport
cell−substrate adhesion
ameboidal−type cell migration
bone development
wound healing
macromolecule glycosylation
UP_PR8
(1699)
DOWN_PR8
(1703)
Cluster
p.adjust
1.2e−08
8.0e−09
4.0e−09
GeneRatio
0.01
0.02
0.03
0.04
0.05


**Figure S3 (A-G)**

Influenza

**H**

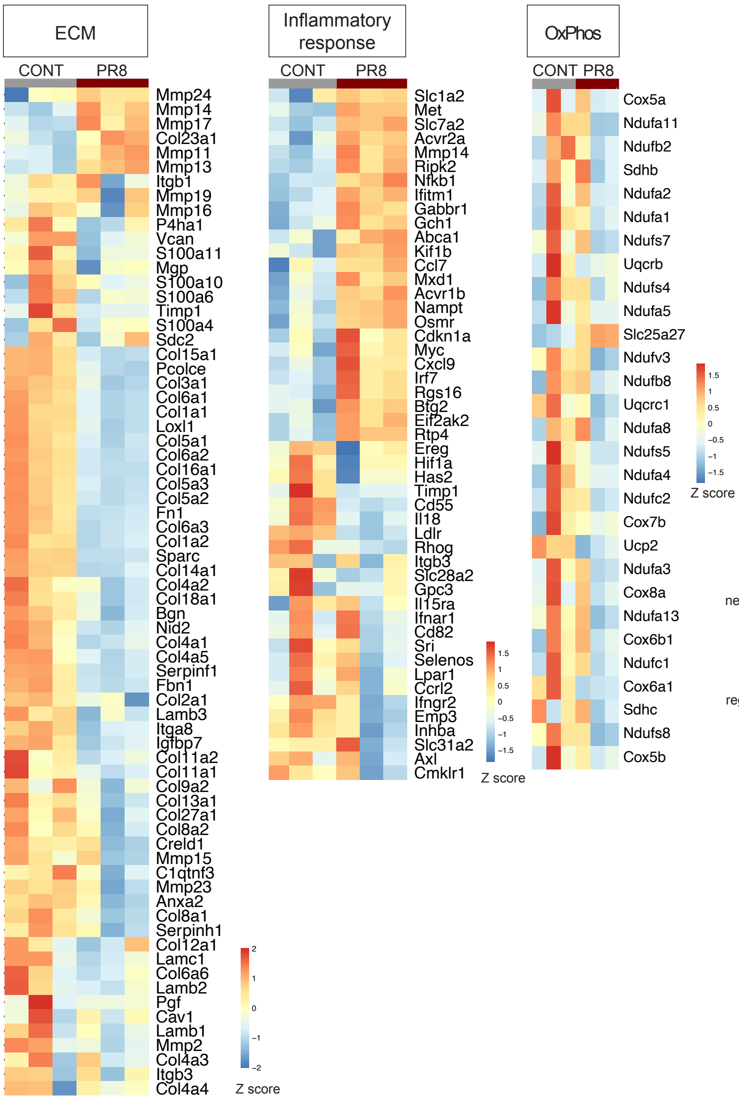


**I**

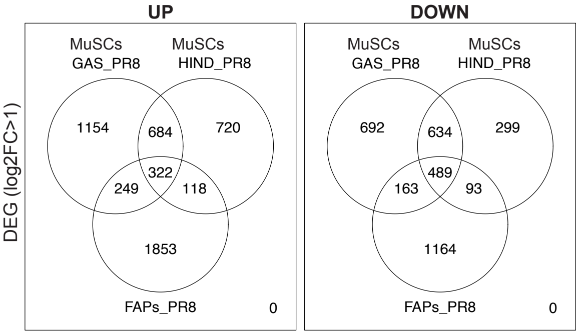


**J**

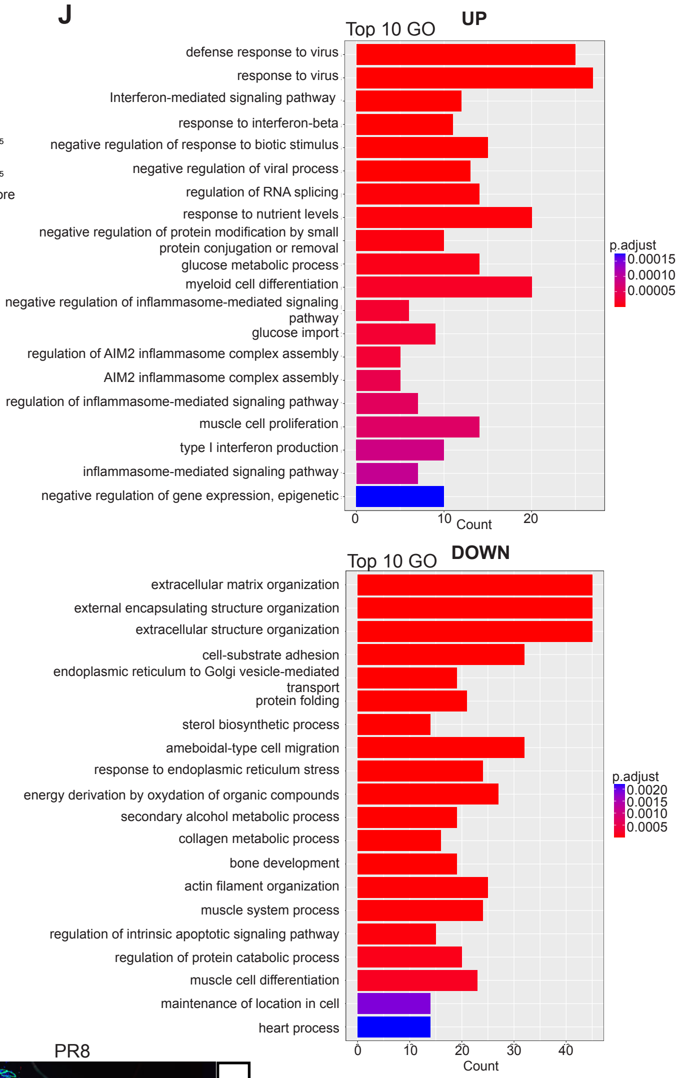


**K**

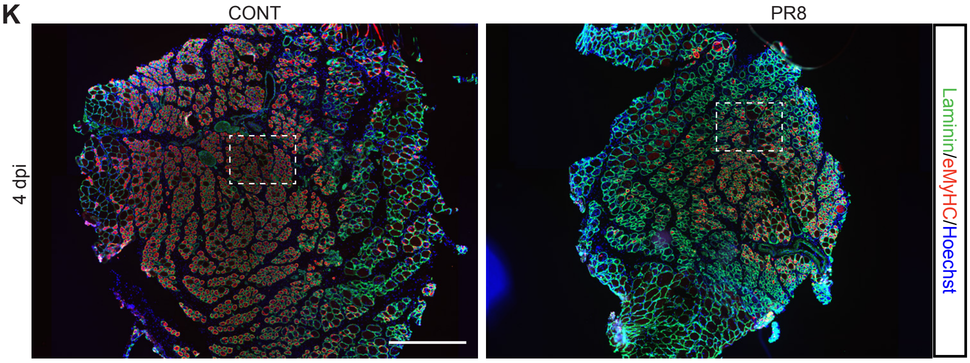


**L**

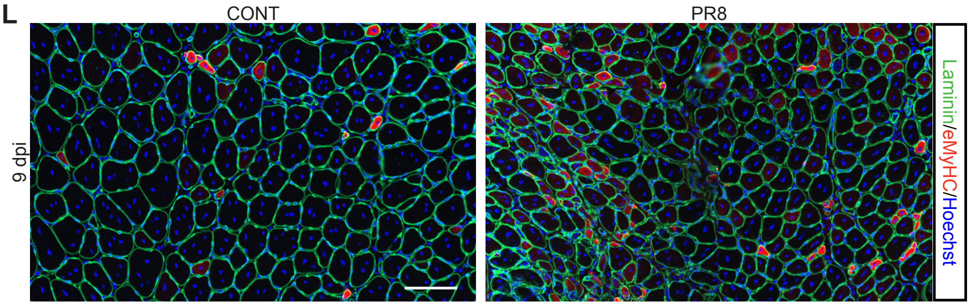


**Figure S3 (H-L)**

**Figure S3. Transcriptomic and metabolic perturbations of FAPs in pathology models.**

**A)** qRT-PCR analysis of gene expression in freshly isolated FAPs (influenza, n=3 control and n=3-4 PR8; cancer-cachexia, n=4/control and LLC1).

**B)** Seahorse extracellular flux quantification of basal and maximal respiration, ATP production, spare respiratory capacity and coupling efficiency in FAPs (Influenza, n=6/control and PR8; cancer-cachexia, n=5/control and LLC1, combined data from two independent experiments).

**C)** Mitochondria mass (MitoT) and membrane potential activity (TMRE) quantification based on mean fluorescence intensity (MFI) measured by FACS in PDGFRα-$GFP^{+}$ FAPs 43 h after $BaCl_2$ injury (n=3/control and PR8).

**D)** Measurement of FAP size based on FACS FSC signal 43 h after injury (Influenza, n=3 $PDGFR\alpha^{H2B-GFP}$ mice/control and PR8, cancer-cachexia, n=8 control and n=6 LLC1).

**E)** PCA plot of bulk RNAseq from freshly isolated FAPs ($Sca1^{+}$ $CD45^{-}$ $CD31^{-}$) of hindlimb muscles from *Tg:Pax7-nGFP* PBS and PR8-infected mice (n=3).

**F)** Mean-Average (MA) plot of log2 fold change versus mean expression of genes from hindlimb FAPs RNAseq in control and PR8-infected mice (n=3).

**G)** Dot plot illustrating gene cluster enrichment categories (padj<0,05) in FAP RNAseq (n=3).

**H)** Heat map of DEGs in FAPs of control and PR8-infected mice for extracellular matrix components (ECM), inflammatory response and oxidative phosphorylation (OxPhos) pathway.

**I)** Venn-diagram illustrating DEGs (PR8 *vs.* control) overlap between RNAseq from total Hindlimb, isolated Gastrocnemius MuSCs (MuSCs_Hind and MuSCs_GAS) and RNAseq from Hindlimb FAPs (Hind). Left and right panels represent up and down-regulated DEGs, respectively.

**J)** Gene ontology terms corresponding to 322 (Up) and 489 (Down) common DEGs between MuSCs and FAPs in PR8-infected mice shown in (I).

**K)** Representative images of TA muscle sections showing immunostaining for embryonic myosin heavy chain (eMyHC, red), laminin (green) and Hoechst (blue) in control and PR8-infected mice at 4 dpi. Insets represent detailed area shown in Figure 3K. Bar, 500µm.

**L)** Representative images of muscle section stained for embryonic myosin heavy chain (eMyHC, red), laminin (green) and Hoechst (blue) in control and PR8-infected mice at 9 dpi. Bar, 50µm. Quantified in Figure 3N.

Error bars represent s.d.; two-sided unpaired *t*-test, *p <0.05; **p <0.01, ns, non-significant.

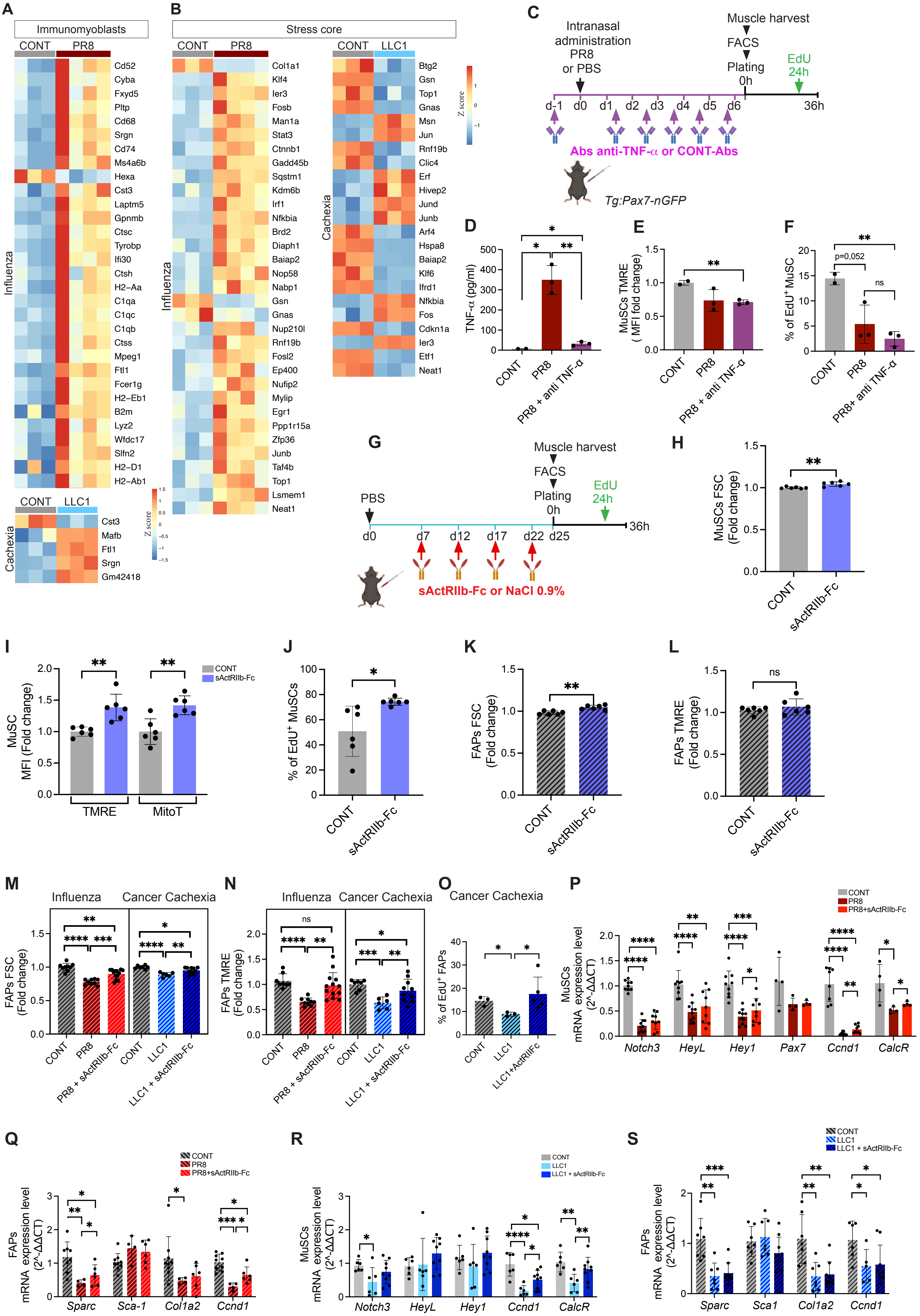

A
Immunomyoblasts
CONT
PR8
Influenza
Cd52
Cyba
Fxyd5
Pltp
Cd68
Srgn
Cd74
Ms4a6b
Hexa
Cst3
Laptm5
Gpnmb
Ctsc
Tyrobp
Ifi30
Ctsh
H2−Aa
C1qa
C1qc
C1qb
Ctss
Mpeg1
Ftl1
Fcer1g
H2−Eb1
B2m
Lyz2
Wfdc17
Slfn2
H2−D1
H2−Ab1
CONT
LLC1
Cachexia
Cst3
Mafb
Ftl1
Srgn
Gm42418
Z score
1.5
1
0.5
0
−0.5
−1
−1.5
B
Stress core
CONT
PR8
Influenza
Col1a1
Klf4
Ier3
Fosb
Man1a
Stat3
Ctnnb1
Gadd45b
Sqstm1
Kdm6b
Irf1
Nfkbia
Brd2
Diaph1
Baiap2
Nop58
Nabp1
Gsn
Gnas
Nup210l
Rnf19b
Fosl2
Ep400
Nufip2
Mylip
Egr1
Ppp1r15a
Zfp36
Junb
Taf4b
Top1
Lsmem1
Neat1
CONT
LLC1
Cachexia
Btg2
Gsn
Top1
Gnas
Msn
Jun
Rnf19b
Clic4
Erf
Hivep2
Jund
Junb
Arf4
Hspa8
Baiap2
Klf6
Ifrd1
Nfkbia
Fos
Cdkn1a
Ier3
Etf1
Neat1
Z score
1
−1
C
Intranasal administration PR8 or PBS
Muscle harvest
FACS
Plating
0h
EdU 24h
36h
d-1 d0 d1 d2 d3 d4 d5 d6
Abs anti-TNF-α or CONT-Abs
Tg:Pax7-nGFP
D
TNF-α (pg/ml)
0 100 200 300 400 500
* * **
CONT
PR8
PR8 + anti TNF-α
E
MuSCs TMRE ( MFI fold change)
0.0 0.5 1.0 1.5
**
CONT
PR8
PR8 + anti TNF-α
F
% of EdU$^+$ MuSC
0 5 10 15 20
**
p=0,052
ns
CONT
PR8
PR8+ anti TNF-α
G
PBS
Muscle harvest
FACS
Plating
0h
EdU 24h
36h
d0 d7 d12 d17 d22 d25
sActRIIb-Fc or NaCl 0.9%
H
MuSCs FSC (Fold change)
0.0 0.5 1.0 1.5
**
CONT
sActRIIb-Fc
I
MuSC MFI (Fold change)
0.0 0.5 1.0 1.5 2.0
** **
TMRE
MitoT
CONT
sActRIIb-Fc
J
% of EdU$^+$ MuSCs
0 20 40 60 80 100
*
CONT
sActRIIb-Fc
K
FAPs FSC (Fold change)
0.0 0.5 1.0 1.5
**
CONT
sActRIIb-Fc
L
FAPs TMRE (Fold change)
0.0 0.5 1.0 1.5
ns
CONT
sActRIIb-Fc
M
Influenza
Cancer Cachexia
FAPs FSC (Fold change)
0.0 0.5 1.0 1.5
** **** ***
* **** **
CONT
PR8
PR8 + sActRIIb-Fc
CONT
LLC1
LLC1 + sActRIIb-Fc
N
Influenza
Cancer Cachexia
FAPs TMRE (Fold change)
0.0 0.5 1.0 1.5 2.0
ns **** **
* *** **
CONT
PR8
PR8 + sActRIIb-Fc
CONT
LLC1
LLC1 + sActRIIb-Fc
O
Cancer Cachexia
% of EdU$^+$ FAPs
0 10 20 30 40
* *
CONT
LLC1
LLC1+ActRIIFc
P
CONT
PR8
PR8+sActRIIb-Fc
MuSCs mRNA expression level (2^-ΔΔCT)
0.0 0.5 1.0 1.5 2.0
**** ****
** ****
*** **** *
**** **** **
* *
Notch3
HeyL
Hey1
Pax7
Ccnd1
CalcR
Q
CONT
PR8
PR8+sActRIIb-Fc
FAPs mRNA expression level (2^-ΔΔCT)
0 1 2 3
* ** *
*
* *** *
Sparc
Sca-1
Col1a2
Ccnd1
R
CONT
LLC1
LLC1 + sActRIIb-Fc
MuSCs mRNA expression level (2^-ΔΔCT)
0 1 2 3
*
* **** *
** **
Notch3
HeyL
Hey1
Ccnd1
CalcR
S
CONT
LLC1
LLC1 + sActRIIb-Fc
FAPs mRNA expression level (2^-ΔΔCT)
0 1 2
*** **
** **
* *
Sparc
Sca1
Col1a2
Ccnd1


**Figure S4**

**Figure S4. Transcriptomic immune and stress signatures and activin signaling in MuSCs and FAPs in pathologies.**

**A)** Heat map of specific immunomyoblast DEGs in MuSCs RNA-seq of influenza and cachexia mice[34].

**B)** Heat map of stress core DEGs present in MuSCs RNA-seq of influenza and cachexia mice[48].

**C)** Scheme of *in vivo* anti-TNF-α treatment. PR8-infected mice received 6 injections of either 500µg of anti-TNF-α antibodies (XT3.11) (PR8 + anti-TNF-α, n=3) or control isotype antibodies (n=3 PR8) over a period of 7 days. Control mice received only intranasal PBS at d0 (n=2 control).

**D)** Elisa for TNF-α quantification in serum collected at day 7 (n=3/control and PR8).

**E)** Quantification of TMRE in MuSCs from mice treated with anti-TNF-α antibodies (n=3).

**F)** Quantification of $EdU^+$ cells in 36 h cultured MuSCs from mice treated with anti-TNF-α antibodies. Cells were pulsed with EdU 12 h before fixation (n=3).

**G)** Scheme sActRIIb-Fc injections in control mice to validate recombinant protein activity.

**H)** MuSC size from FACS FSC signal of control mice treated with sActRIIb-Fc (n=6).

**I)** Mitochondria activity (TMRE and MitoTracker) in freshly isolated MuSCs from control mice treated with sActRIIb-Fc (n=6).

**J)** Quantification of EdU incorporation in MuSCs cultured for 36 h. Freshly isolated MuSCs were isolated after sActRIIb-Fc treatment. Cells were pulsed with EdU 12h before fixation (n=6).

**K)** FAP size from FACS FSC signal in control mice treated with sActRIIb-Fc (n=6).

**L)** Mitochondria activity (TMRE) in freshly isolated FAPs of control mice treated with sActRIIb-Fc (n=6).

**M)** FAP size from FACS FSC signal in mice treated with sActRIIFc (Influenza, n=9/control and PR8; and n=13 PR8+sActRIIb-Fc; cancer-cachexia, n=7 control; n=6 LLC1, and n=10 LLC1+sActRIIb-Fc).

**N)** Mitochondria membrane potential activity (TMRE) in FAPs of mice treated with sActRIIb-Fc (Influenza, n=9/control and PR8; and n=13 PR8+sActRIIb-Fc; cancer-cachexia, n=7 control, n=6 LLC1, and n=10 LLC1+sActRIIb-Fc).

**O)** Quantification of EdU incorporation in FAPs cultured for 36 h after sActRIIb-Fc treatment (cancer-cachexia, n=3 control and LLC1, and n=5 LLC1+sActRIIb-Fc).

**P)** qRT-PCR analysis of quiescence-related markers in freshly isolated Pax7-$nGFP^+$ MuSCs from PBS or PR8-infected mice treated with sActRIIb-Fc (Influenza, n=4-8 control, n=4-10 PR8; and n=11 PR8+sActRIIb-Fc).

**Q)** qRT-PCR analysis of quiescence-related markers in freshly isolated FAPs of PBS or PR8-infected mice treated with sActRIIb-Fc (Influenza, n=7-8 control, n=4 PR8; and n=6 PR8+sActRIIb-Fc; cancer-cachexia, n=7 control; n=6 LLC1, and n=9 LLC1+sActRIIb-Fc).

**R)** qRT-PCR analysis of quiescence-related markers in freshly isolated Pax7-$nGFP^+$ MuSCs of control and LLC1-injected mice treated with sActRIIb-Fc (cancer-cachexia, n=6 control; n=6 LLC1, and n=9 LLC1+sActRIIb-Fc).

**S)** qRT-PCR analysis of quiescence-related markers in freshly isolated FAPs of control and LLC1-injected mice treated with sActRIIb-Fc (cancer-cachexia, n=7 control; n=4-6 LLC1, and n=6-7 LLC1 sActRIIb-Fc).

Graphs M to Q and graphs R and S represent combined data from three and two independent experiments, respectively.

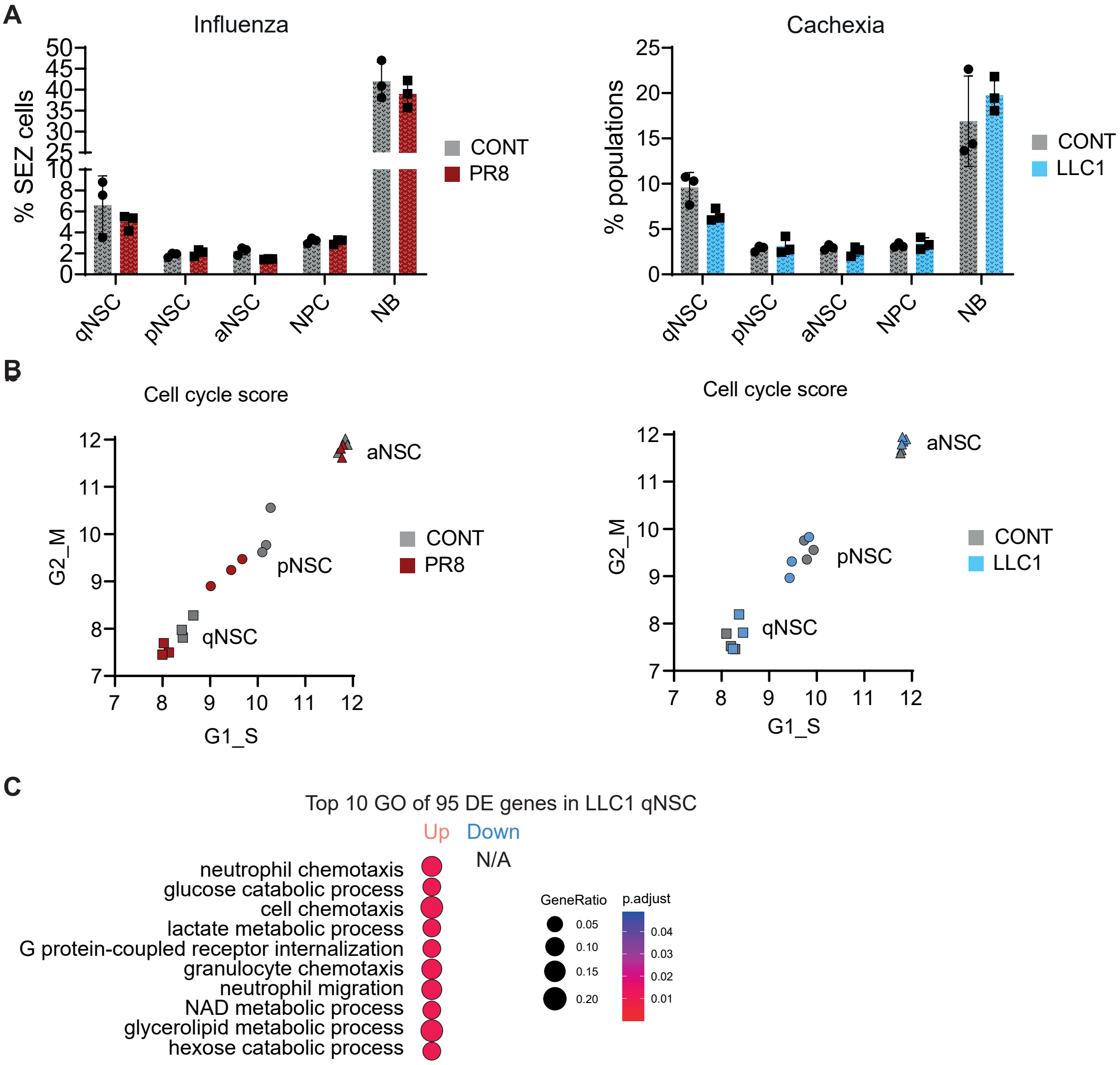

A
Influenza
% SEZ cells
50
45
40
35
30
25
10
8
6
4
2
0
qNSC
pNSC
aNSC
NPC
NB
CONT
PR8
Cachexia
% populations
25
20
15
10
5
0
qNSC
pNSC
aNSC
NPC
NB
CONT
LLC1
B
Cell cycle score
G2_M
12
11
10
9
8
7
7 8 9 10 11 12
G1_S
aNSC
pNSC
qNSC
CONT
PR8
Cell cycle score
G2_M
12
11
10
9
8
7
7 8 9 10 11 12
G1_S
aNSC
pNSC
qNSC
CONT
LLC1
C
Top 10 GO of 95 DE genes in LLC1 qNSC
Up
Down
N/A
neutrophil chemotaxis
glucose catabolic process
cell chemotaxis
lactate metabolic process
G protein-coupled receptor internalization
granulocyte chemotaxis
neutrophil migration
NAD metabolic process
glycerolipid metabolic process
hexose catabolic process
GeneRatio
0.05
0.10
0.15
0.20
p.adjust
0.04
0.03
0.02
0.01


**Figure S5**

**Figure S5. Quiescent neural stem cell dysregulations in pathology models.**

**A)** Percentage of neurogenic SEZ cell types in PR8 and LLC1 mice *vs*. controls (Influenza, n=3 control and n=3 PR8; cancer cachexia, n=3 control and n=3 LLC1).

**B)** G2/M and G1/S combined cell cycle score. In the PR8 context, quiescent (q+p) NSC display a reduced score, while no apparent changes are observed in the more chronic LLC1 model.

**C)** GO categories of DEGs in qNSCs of LLC1 *vs*. control samples.

Error bars represent s.d.; two-sided unpaired *t*-test, $*p < 0.05$; $**p < 0.01$, $***p < 0.001$, ns, non-significant.
